# QuickClade for rapid cross-domain taxonomic classification of contigs and genome assemblies

**DOI:** 10.64898/2026.12.09.772722

**Authors:** Brian Bushnell, Frederik Schulz, Juan C. Villada

**Author notes:** Correspondence to Brian Bushnell or Juan C. Villada.

## Abstract

Metagenome-assembled genomes (MAGs) group contigs into microbial population genomes, yet binning leaves many assembled contigs outside MAG catalogs. We present QuickClade, a cross-domain taxonomic classifier for individual contigs, genome bins and assemblies that combines oligonucleotide composition, 25-mer sketches and small-subunit rRNA genes while reporting calibrated confidence at each rank. On 390,000 fragments from cellular genomes, viruses, organelles and plasmids, QuickClade reached ∼98% mean genus accuracy on bacterial and archaeal fragments ≥100 kb and retained ∼81% after excluding matching reference taxids to simulate novel genomes, compared with ∼97% and ∼50% for BLAST-based BlobTools2. QuickClade classified 1,000 bacterial assemblies in ∼1.7 min versus ∼43 min for GTDB-Tk, and its fast mode ran within 8 GiB of memory. Across 296 environmental metagenomes, QuickClade detected 39 fungal and algal families, 36 only on contigs outside MAG catalogs, with protein alignments and an independent *Suillus cothurnatus* genome supporting unbinned calls. In 202 metagenomes, QuickClade also assigned taxonomy to unbinned methane-oxidation marker contigs and linked four candidate methanobactin loci to Beijerinckiaceae or Methylocystaceae. Classifying individual contigs extends taxonomic recovery beyond MAG catalogs and links genes on unbinned contigs to candidate host lineages.

## Introduction

Metagenomic studies have recovered genomes from thousands of uncultivated bacterial and archaeal lineages and from microbial eukaryotes across environmental and host-associated microbiomes.^1–5^ Metagenome-assembled genomes (MAGs) link genes across contigs to the same microbial population. Binning algorithms reconstruct MAGs using sequence composition and read-depth variation across samples.^6,7^ Many contigs remain unbinned, particularly those carrying rRNA genes or mobile genetic elements. Short-read binning also recovers plasmids less often than chromosomes.^8,9^ Genes can be absent from MAG catalogs even when assembled contigs contain enough sequence to infer their taxonomic origin.

The taxonomic rank at which a contig can be classified depends on how closely its source organism is related to reference genomes.^10,11^ Nucleotide-alignment tools such as Taxator-tk assign lineages by matching homologous segments of query contigs to reference genomes.^12^ Protein homology extends classification to more distant relatives. MyTaxa weights genes by their ability to distinguish taxa at each rank,^13^ CAT and MMseqs2 taxonomy combine protein-alignment calls across predicted genes on a contig, and BAT applies this approach to genome bins.^14,15^ Short contigs can still be classified this way when conserved genes are present, but homology-based methods depend on recognizable protein homologs in reference databases.

Oligonucleotide frequencies span both coding and intergenic regions and can classify contigs from a single sample without multi-sample coverage profiles. PhyloPythia and PhyloPythiaS+ classify metagenomic fragments from oligonucleotide frequencies, and PhymmBL combines sequence-composition models with alignments.^16–18^ Taxometer combines tetranucleotide frequencies with coverage profiles to refine existing contig assignments.^19^ Exact k-mer sketches, as in Mash and sourmash, provide a complementary way to search large reference collections.^20,21^

Alignment and exact *k*-mer classifiers lose sensitivity on unrepresented lineages, while composition-based tools rarely scale across all domains of life or report calibrated confidence at each rank. We present QuickClade, part of BBTools,^22^ for cross-domain taxonomic classification of individual contigs, genome bins and assemblies. QuickClade indexes reference profiles by GC content, filters candidates by dinucleotide composition and compares canonical 3- to 5-mer frequencies using a GC-adjusted distance. It can combine that composition score with 25-mer sketches and small-subunit ribosomal RNA (SSU rRNA) gene alignments to resolve both known and divergent taxa. A neural-network model estimates confidence separately at each rank, so a contig can receive a high-confidence family assignment even when its genus remains uncertain. Using RefSeq genomes, organelles and plasmids, we benchmarked classification accuracy and compared QuickClade with Kraken 2^23^ and BLAST-based BlobTools2^24,25^ on genomic fragments. We also measured runtime and memory use, applied QuickClade to environmental metagenome assemblies to detect eukaryotic lineages outside MAG catalogs, and evaluated its taxonomic assignments on contigs carrying methane-oxidation marker genes or candidate methanobactin biosynthetic loci.

## Results

### Overview of QuickClade and confidence calibration

QuickClade can classify a single contig or pool all contigs from a genome bin or assembly into one query (Figure 1a). It counts 3-, 4- and 5-mers, combining each *k*-mer with its reverse complement (Figure 1b). It narrows the search using GC content and dinucleotide composition, then compares remaining references with a GC-adjusted distance (Figure 1c,d). In fast mode, QuickClade stops after this composition comparison. The 32k and 4k modes also compare 25-mer sketches (32,768 or 4,096 buckets) and align 16S or 18S rRNA genes when present in both query and reference. QuickClade reports the predicted lineage together with a confidence score at each taxonomic rank (Figure 1e).

**Figure 1.**
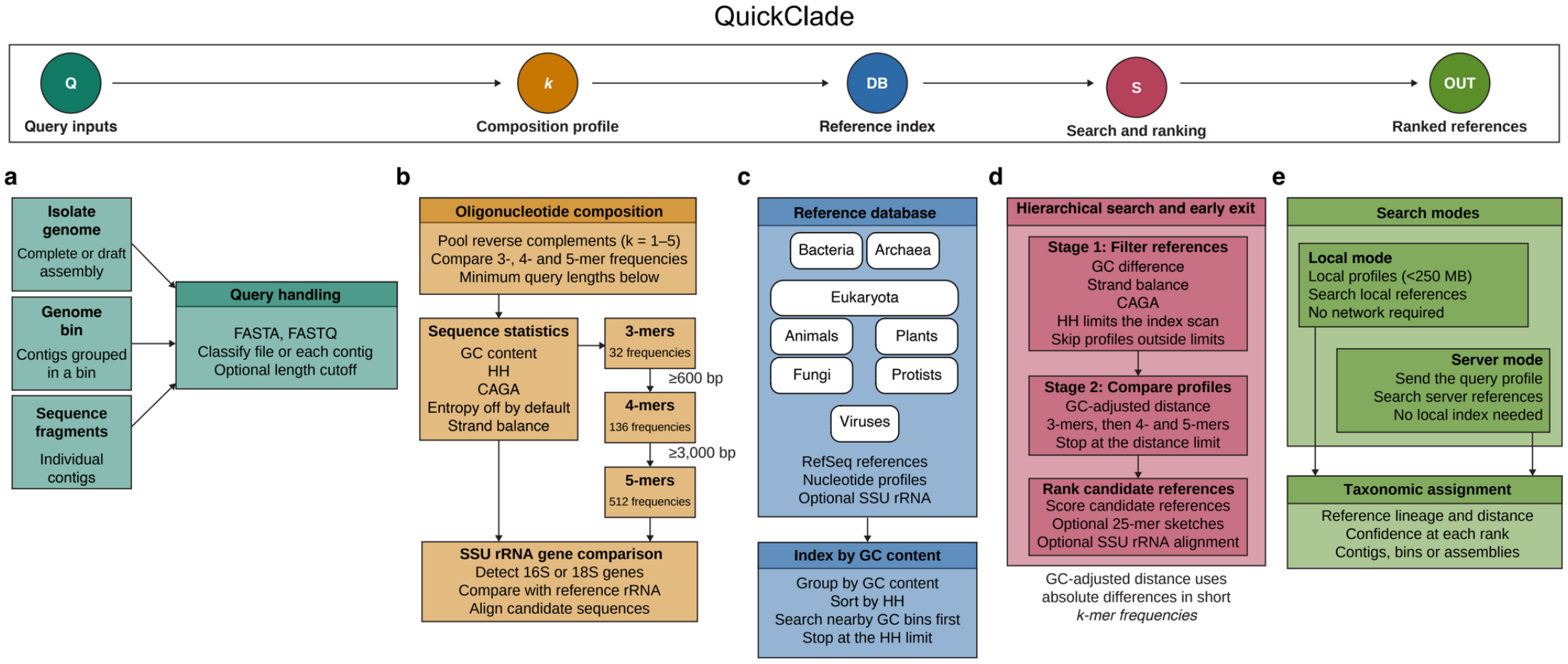
Taxonomic classification with QuickClade. **a**, QuickClade accepts FASTA or FASTQ input and classifies individual contigs or pools all contigs from a genome bin or isolate assembly into a single query. **b**, QuickClade pools each *k*-mer with its reverse complement to compute canonical 3-, 4- and 5-mer frequencies (32, 136 and 512 features, respectively), including 4-mers for queries ≥600 bp and 5-mers for queries ≥3,000 bp. The profile also records GC content, strand balance and two dinucleotide statistics, HH and CAGA (Methods); entropy scoring was disabled here. When enabled, QuickClade also detects 16S or 18S rRNA genes for alignment to reference rRNA sequences. **c**, RefSeq reference profiles spanning bacteria, archaea, eukaryotes and viruses are grouped by GC content and sorted by HH, alongside optional small-subunit ribosomal RNA (SSU rRNA) references. DB, database. **d**, Within nearby GC bins, QuickClade filters references by GC difference, strand balance, CAGA and HH limits, then sums GC-adjusted absolute differences in 3-, 4- and 5-mer frequencies and stops once a reference exceeds the distance limit. QuickClade 32k and 4k also compare 25-mer sketches and SSU rRNA gene sequences when present in both query and reference. **e**, Local and server searches return ranked references, the predicted lineage and a confidence score at each rank. The <250 MB size shown for local mode reflects compressed composition profiles; optional sketch databases require additional storage.

**Extended Data Figure 1.**
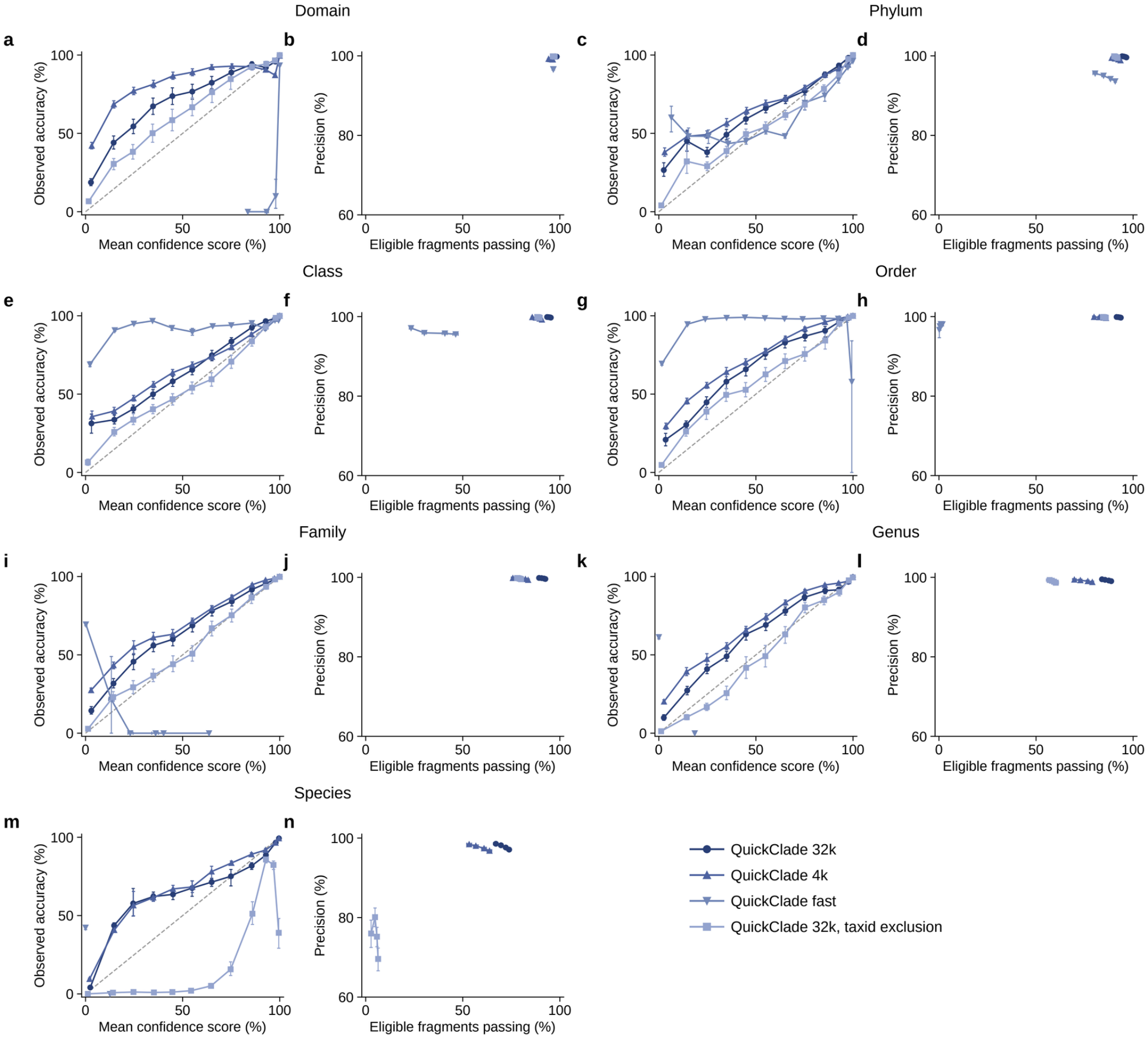
Calibration of QuickClade confidence scores. **a,b**, Domain. **c,d**, Phylum. **e,f**, Class. **g,h**, Order. **i,j**, Family. **k,l**, Genus. **m,n**, Species. In each pair, the left panel compares mean confidence score with observed accuracy across confidence bins from the 390,000-fragment benchmark. The dashed diagonal marks perfect calibration, and lines connect points when at least four bins contain fragments. The right panel plots precision against the percentage of eligible fragments (those with a named taxon at that rank in NCBI Taxonomy) passing 70%, 80%, 90% or 95% confidence cutoffs. Calibration includes eligible fragments with a reported score, unscored fragments fail all cutoffs, and all fragments are weighted equally. No QuickClade fast call reached 70% confidence at family, genus or species, so its precision is undefined at those ranks. Error bars show 95% intervals from 1,000 bootstrap resamples of source assemblies and organelle or plasmid references (resampled within sequence groups for the confidence cutoffs). In the taxid-exclusion run, QuickClade 32k omitted references sharing the query’s NCBI taxid. Full calibration metrics and cutoff values are provided across ranks (Supplementary Tables 1 and 2).

We evaluated confidence calibration across all three QuickClade modes on the 390,000-fragment benchmark described below. QuickClade 32k confidence scores were conservative at every rank, with mean confidence slightly below observed accuracy. Expected calibration error was below 1 percentage point at domain, below 2 points from phylum to genus, and ∼4 points at species (Extended Data Figure 1a–n and Supplementary Table 1). At the genus rank, ∼89% of fragments with a known genus passed a 70% confidence cutoff (99% correct), and 84% passed a 95% cutoff (>99% correct; Supplementary Table 2). QuickClade 4k stayed calibrated within ∼6 percentage points across all ranks. Confidence scores from QuickClade fast remained below 70% at family, genus and species, even for correct calls, so confidence cutoffs in fast mode are useful mainly from domain to class.

### Classification accuracy on genomic fragments

Metagenomic contigs vary in length and derive from cellular genomes, viruses, organelles or plasmids. We tested QuickClade on 390,000 fragments (1 kb to 1 Mb) sampled from 12,295 genome assemblies and 3,000 organelle or plasmid sequences in RefSeq. For bacteria, archaea, eukaryotes and viruses, we sampled one assembly per species and scored fragments against the source organism. For plastids, mitochondria and plasmids, we sampled one sequence per host species and scored fragments against that host (for plasmids, the organism from which the plasmid was sequenced; Figure 2a,b and Supplementary Table 3). Each sequence group and length contained 5,000 fragments (Figure 2c). Fewer references were long enough for the largest sizes, and only four mitochondrial genomes supplied 1,000-kb fragments. Accuracy was measured as sensitivity at each rank, counting unassigned fragments as incorrect and weighting each source equally. Kraken 2 and BlobTools2 were tested on the same fragments.

**Figure 2.**
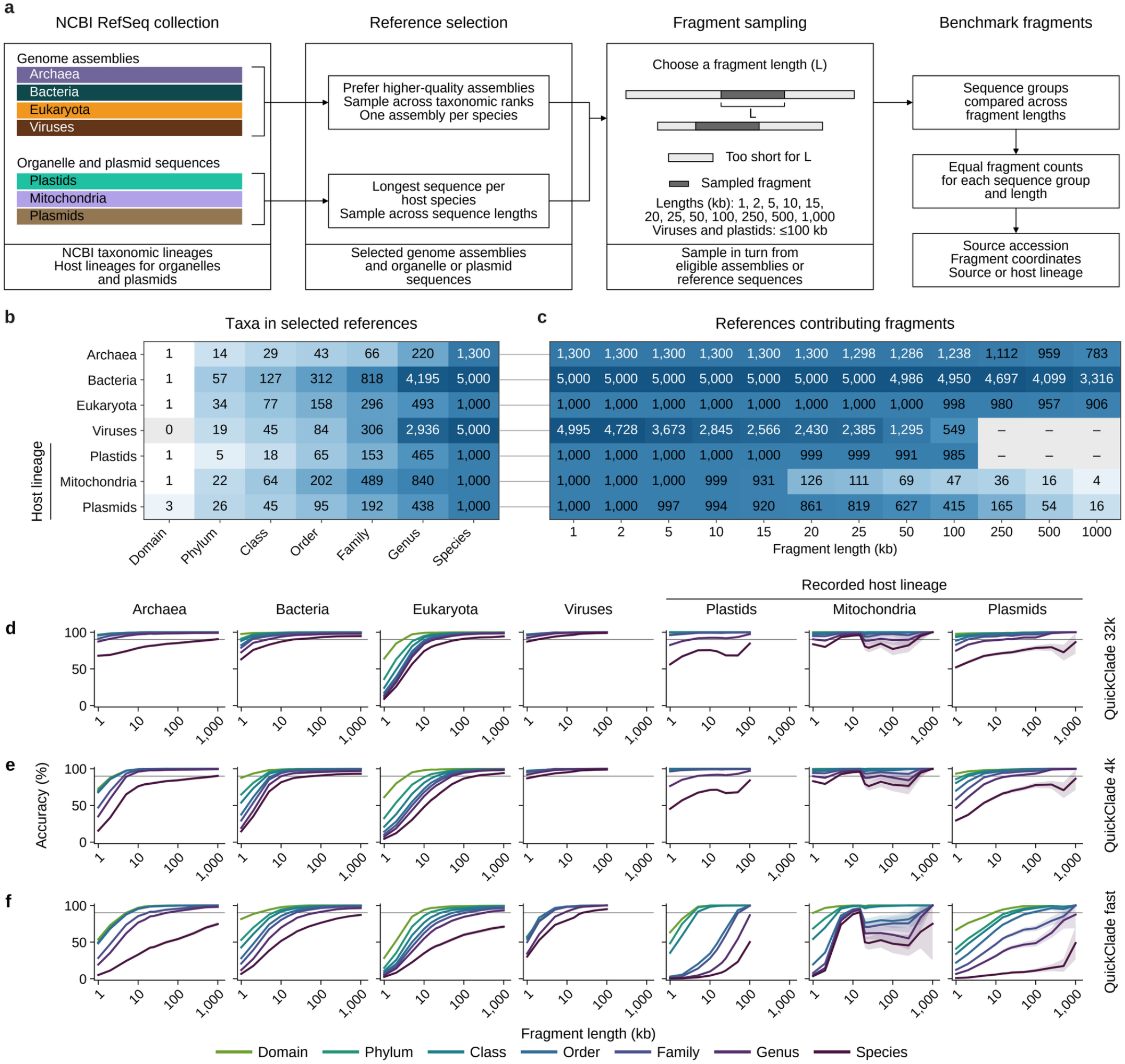
Benchmark design and accuracy of QuickClade on genomic fragments. **a**, Benchmark sampling workflow across the seven RefSeq sequence groups: one genome assembly per species for bacteria, archaea, eukaryotes and viruses, and one reference sequence per host species for plastids, mitochondria and plasmids. Dark segments mark sampled fragments of length L (viruses and plastids tested up to 100 kb). **b**, Distinct taxa represented at each rank (host taxonomy for organelles and plasmids). **c**, Contributing assemblies or sequences at each fragment length (12,295 assemblies and 3,000 organelle or plasmid sequences total, ranging from 4 to 5,000 per group and length; five viral assemblies had no sequence ≥1 kb). Gray cells mark the undefined viral domain in **b** and untested lengths in **c**. **d–f**, Classification accuracy of QuickClade 32k (**d**), 4k (**e**) and fast (**f**) on 390,000 fragments (5,000 per group and length). Calls count as correct when predicted and source (or RefSeq host) lineages match at the shown rank or finer. Unassigned fragments count as incorrect, and fragments lacking a named source taxon at that rank are excluded. Curves show means weighting each contributing source equally, shaded bands show 95% bootstrap intervals (1,000 resamples of sources), and horizontal lines mark 90% accuracy.

**Extended Data Figure 2.**
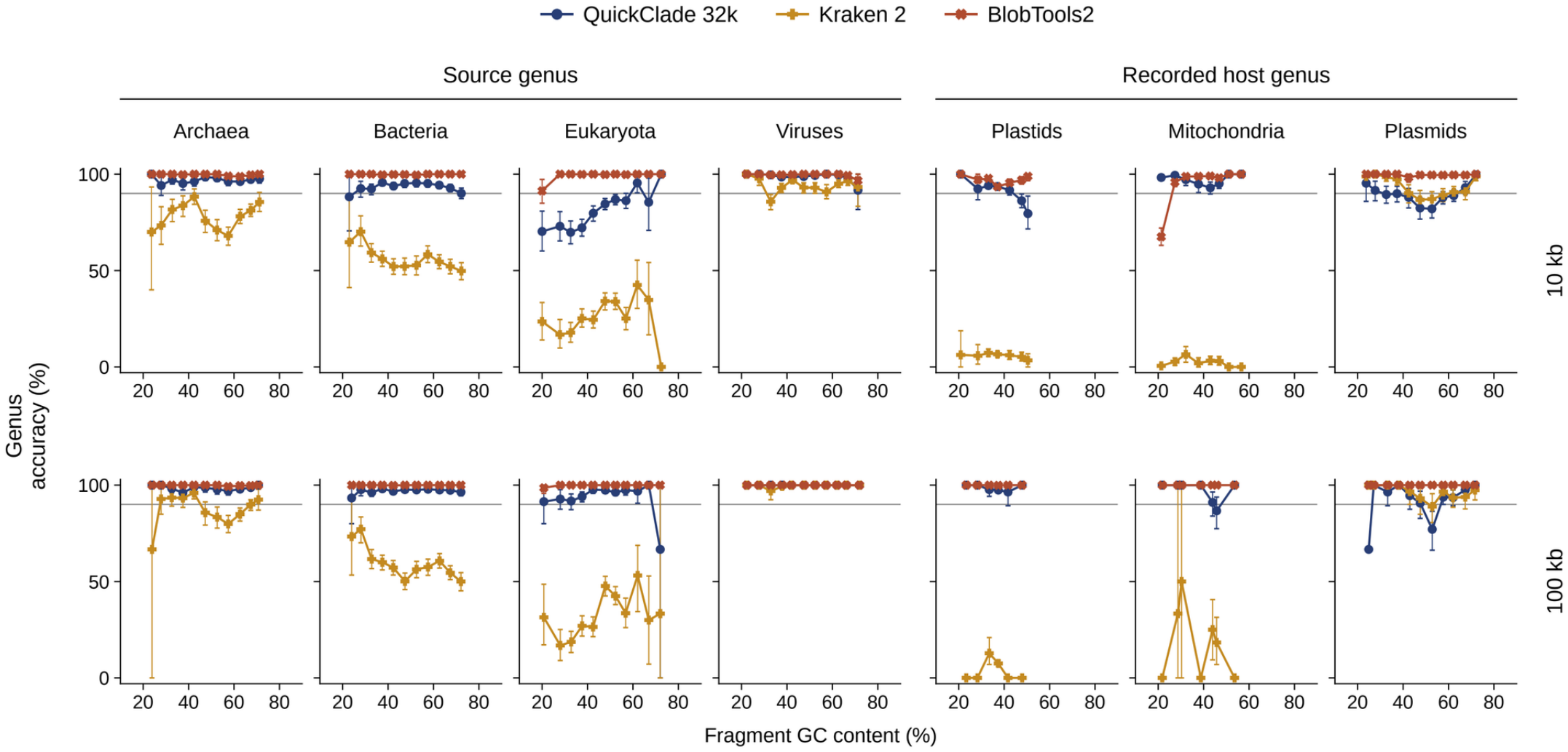
Genus accuracy across fragment GC content. Columns show the seven sequence groups, scored against source genus for cellular genomes and viruses and against RefSeq host genus for plastids, mitochondria and plasmids. Rows show 10-kb and 100-kb fragments. All three classifiers were tested on the same 5,000 fragments per group and length (68,930 of 70,000 had a named genus). Each point plots mean fragment GC content and genus accuracy within a GC bin, averaged first within each source and then equally across sources. Lines connect adjacent populated bins, and error bars show 95% paired bootstrap intervals (1,000 resamples of sources). The 138 populated bins each include 1–928 sources; a single source can span multiple bins, and taxonomic composition varies across bins. Horizontal lines mark 90% accuracy.

**Extended Data Figure 3.**
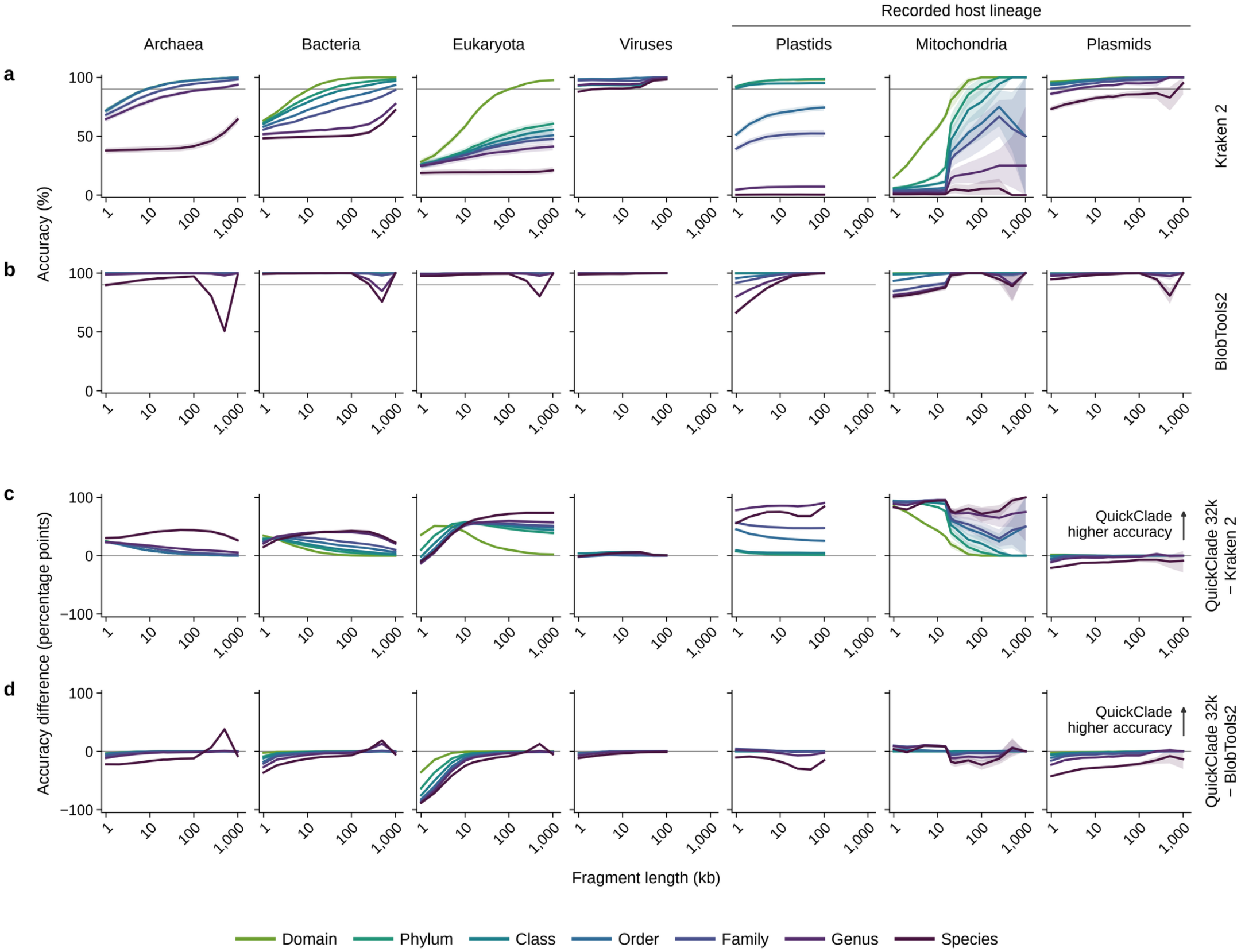
Accuracy of Kraken 2 and BlobTools2 compared with QuickClade. **a,b**, Classification accuracy of Kraken 2 (**a**, PlusPFP-16 database) and BlobTools2 (**b**, megablast bit-score summation against a database containing all benchmark source sequences) on the 390,000-fragment benchmark (Figure 2). **c,d**, Paired accuracy difference (percentage points) between QuickClade 32k and Kraken 2 (**c**) or BlobTools2 (**d**); positive values favor QuickClade. Organelle and plasmid fragments were scored against RefSeq host lineages, and viruses and plastids were tested up to 100 kb. Scoring, source weighting and 95% bootstrap bands (1,000 paired resamples of sources) match the fragment benchmark (Figure 2). Horizontal lines mark 90% accuracy in **a,b** and zero difference in **c,d**. Full paired test statistics across ranks are tabulated separately (Supplementary Table 4).

**Extended Data Figure 4.**
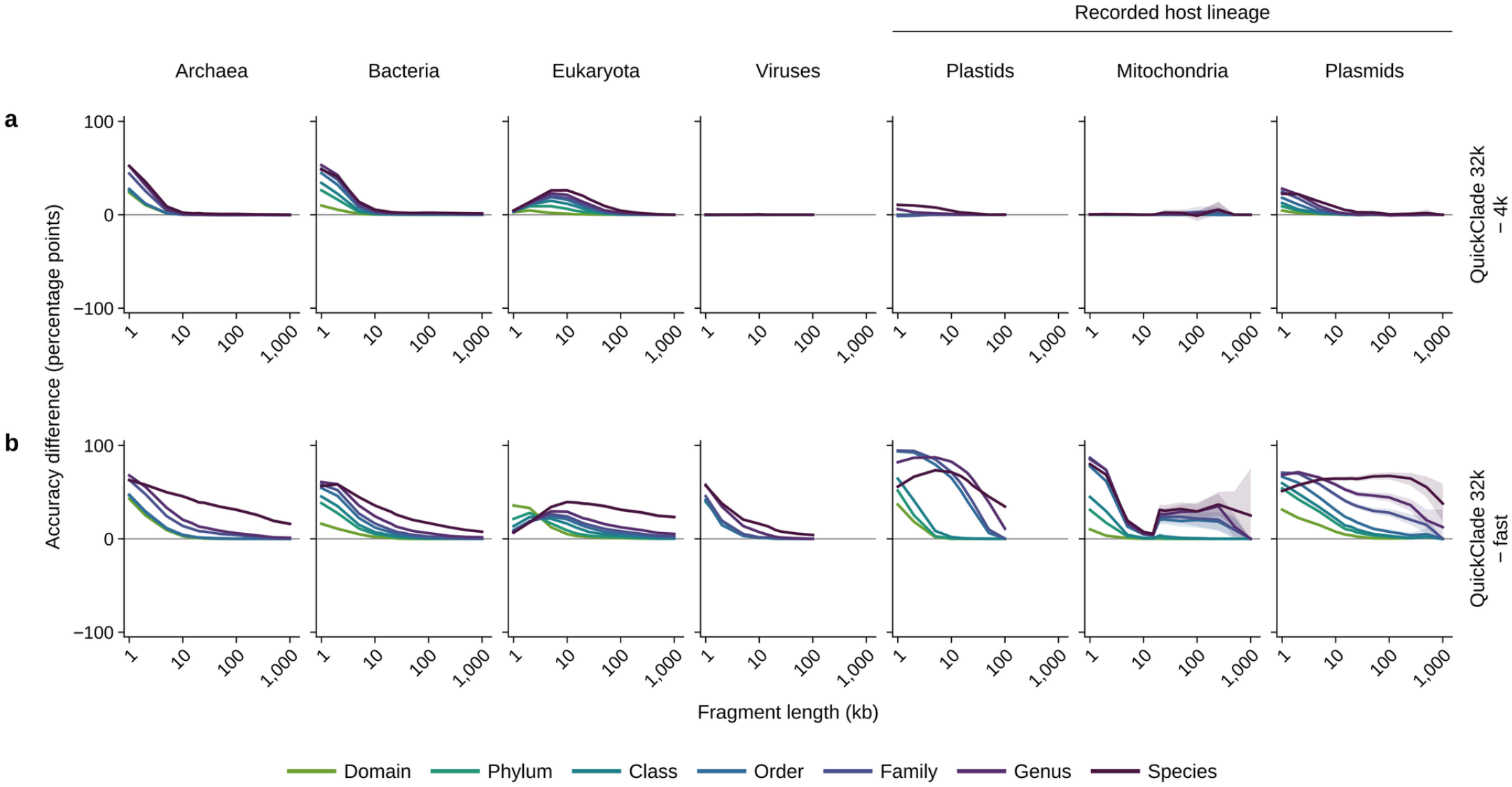
Accuracy differences among QuickClade configurations. **a,b**, Paired accuracy difference (percentage points) between QuickClade 32k and QuickClade 4k (**a**) or QuickClade fast (**b**) on the 390,000-fragment benchmark (Figure 2; 537 group, length and rank combinations with a named source taxon). Positive values favor 32k. QuickClade 32k and 4k combine composition profiles with 25-mer sketches (32,768 or 4,096 buckets) and SSU rRNA alignments, while fast mode uses composition alone. Scoring, source weighting and 95% paired bootstrap bands (1,000 resamples of sources) match the fragment benchmark (Figure 2). Horizontal lines mark zero difference. Full paired test statistics across ranks are tabulated separately (Supplementary Table 4).

**Extended Data Figure 5.**
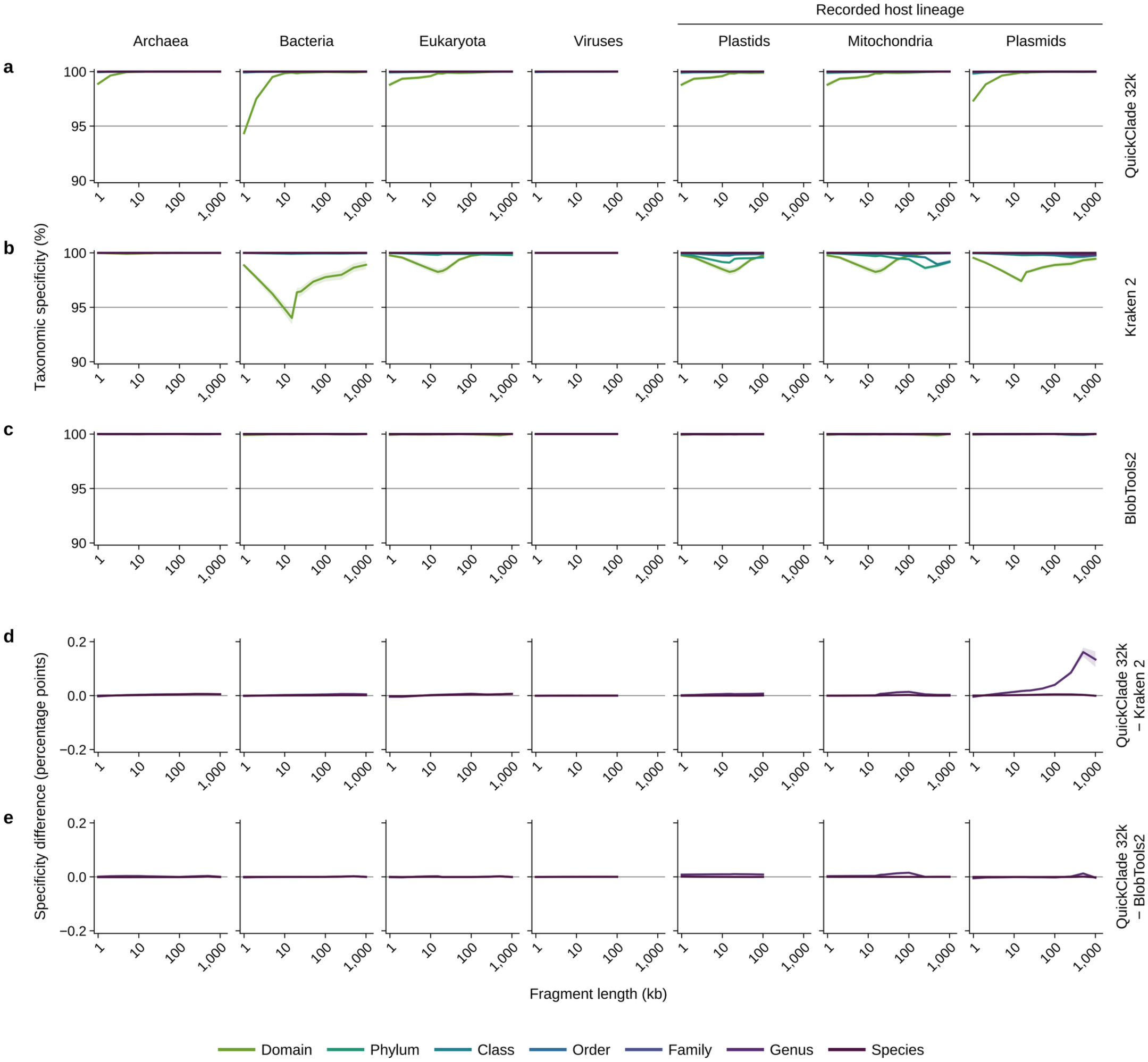
Taxonomic specificity of QuickClade, Kraken 2 and BlobTools2. **a–c**, Taxonomic specificity of QuickClade 32k (**a**), Kraken 2 (**b**) and BlobTools2 (**c**) across the 390,000-fragment benchmark. For each target taxon, negative queries were all same-length fragments from other named taxa at that rank across all sequence groups (RefSeq host taxon for organelles and plasmids). Fragments assigned elsewhere or left unassigned counted as true negatives. Specificity was averaged across negative sources and then equally across target taxa in each sequence group, using higher ranks to disambiguate homonyms (viruses have no NCBI domain). **d,e**, Paired difference in genus and species specificity (percentage points) between QuickClade 32k and Kraken 2 (**d**) or BlobTools2 (**e**); positive values favor QuickClade. Shaded bands show 95% paired bootstrap intervals (1,000 resamples of sources within sequence groups, keeping target taxa fixed). Horizontal lines mark 95% specificity in **a–c** and zero difference in **d,e**.

Across all three QuickClade modes, accuracy improved on longer fragments and at broader taxonomic ranks (Figure 2d–f). On 100-kb bacterial fragments, genus accuracy reached ∼97% for QuickClade 32k, ∼96% for 4k and ∼91% for fast. Among all tested combinations of classifier, sequence group and rank, 246 reached 95% mean accuracy at one or more lengths; requiring the lower 95% confidence bound to also reach 95% raised the minimum length for 65 combinations and left three below 95% at all lengths.

QuickClade relies on sequence composition, so we checked whether accuracy varied with GC content. On bacterial fragments, QuickClade 32k genus accuracy stayed between ∼88% and ∼96% across GC bins at 10 kb and between ∼93% and ∼98% at 100 kb. QuickClade 32k outperformed Kraken 2 for host genus in all 28 mitochondrial and plastid GC bins at 10 and 100 kb, and Kraken 2 led in 15 of 22 plasmid bins. BlobTools2 reached higher genus accuracy than QuickClade 32k in 100 of 138 GC bins across all seven sequence groups, though the taxa represented varied across bins (Extended Data Figure 2).

On fragments ≥100 kb, mean genus accuracy across all seven sequence groups was ∼97% for QuickClade 32k and ∼98% for BlobTools2 (averaged across the 22 tested group and length combinations). BlobTools2 searched a BLAST database containing every source genome from the benchmark, while QuickClade and Kraken 2 used their standard reference databases. For Kraken 2, this was the 16 GB PlusPFP-16 index, whose eukaryotic references are limited to human, protozoan, fungal and plant genomes (Extended Data Figure 3a,b). Across all 537 paired comparisons by sequence group, length and rank (5% false discovery rate), QuickClade 32k was more accurate than Kraken 2 in 413 cases and less accurate in 32 (Extended Data Figure 3c and Supplementary Table 4). BlobTools2 was more accurate than QuickClade 32k in 335 cases and less accurate in 35, mainly on short fragments and at finer ranks (Extended Data Figure 3d).

Comparing QuickClade modes on bacterial fragments, 32k and 4k sketches gave similar species accuracy at 100 kb (∼93% versus ∼91%) but differed at 1 kb (∼63% versus ∼15%; Extended Data Figure 4a). Fast mode, which uses composition alone, was less accurate than 32k at finer ranks but still reached ∼91% genus accuracy on 100-kb bacterial fragments (Figure 2f and Extended Data Figure 4b).

When QuickClade 32k missed or misclassified the genus of bacterial or archaeal fragments ≥100 kb, it still identified the correct family in ∼54% of bacterial cases and ∼68% of archaeal cases (weighting each source with an error equally; Supplementary Information). Genus specificity exceeded 99.8% for QuickClade 32k, Kraken 2 and BlobTools2 across every sequence group and fragment length (Extended Data Figure 5a–c), with only minor differences among classifiers at genus and species (Extended Data Figure 5d,e). Specificity treats unassigned fragments from other taxa as true negatives, so it complements rank-level sensitivity.

### Genus-level accuracy holds for fragments from novel genomes

Many contigs in environmental metagenomes come from organisms missing from reference databases. To test how classifiers handle novel genomes, we repeated the benchmark after removing references closely matching each query. For QuickClade 32k, we excluded all references with the same NCBI taxid as the query; because an assembly taxid can sit below species rank, other genomes from the same species could still remain (Figure 3a). For BlobTools2, we removed BLAST hits to the source assembly, organelle or plasmid sequence and reclassified each fragment from the remaining hits in the original search (up to 50 targets; Figure 3b). After exclusion, mean genus accuracy on bacterial and archaeal fragments ≥100 kb was ∼81% for QuickClade 32k compared with ∼50% for BlobTools2. Part of this gap reflects database coverage: QuickClade searched its RefSeq-derived reference set, while the BLAST database held only the 15,300 benchmark genomes and sequences (one assembly per species). After removing the source assembly, another genome from the same genus remained in the BLAST database for ∼28% of bacterial assemblies (1,386 of 5,000) compared with ∼94% of archaeal assemblies (1,225 of 1,300; Supplementary Table 3).

**Figure 3.**
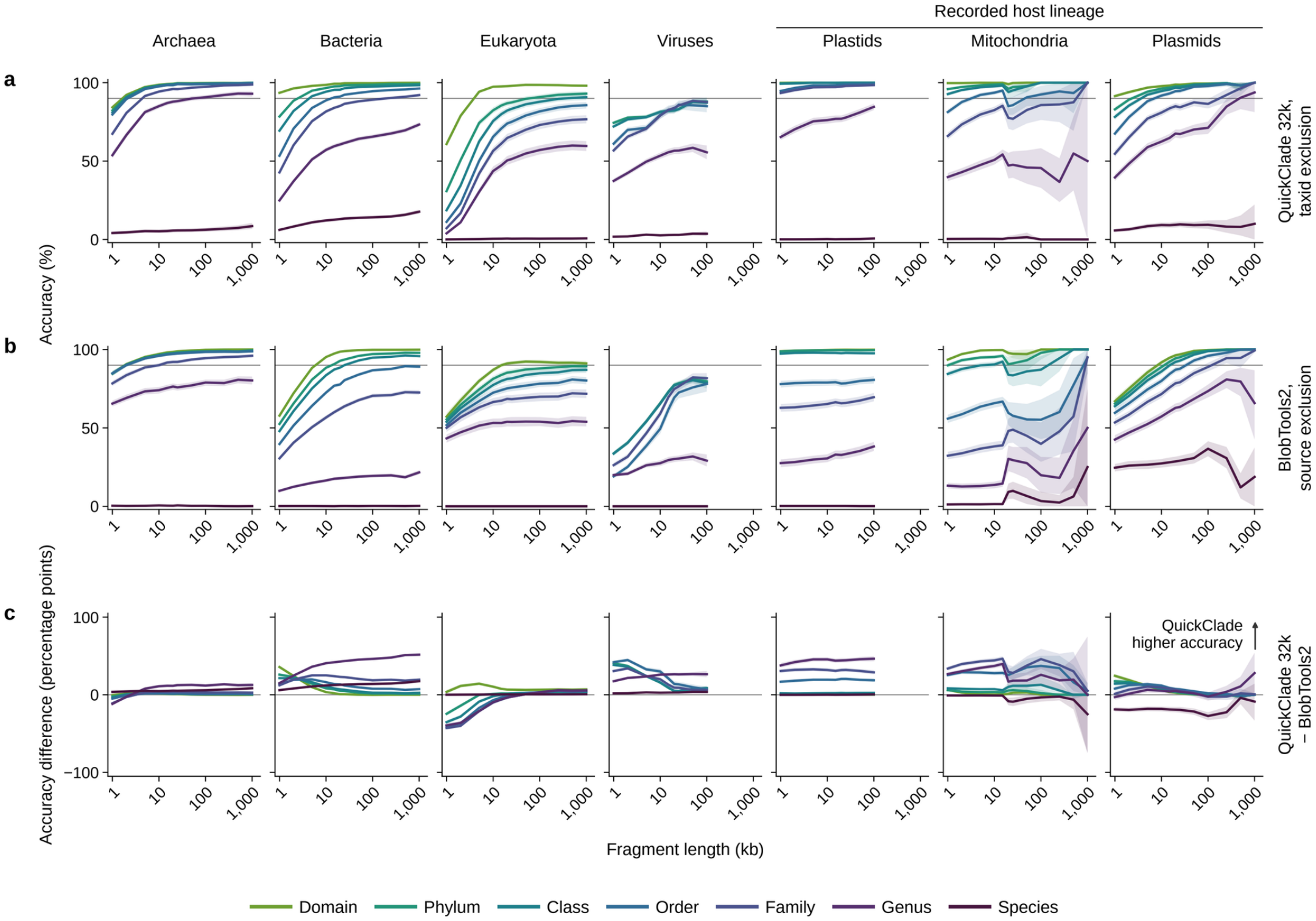
Classification accuracy for fragments from novel genomes. **a**, Accuracy of QuickClade 32k after excluding references with the same NCBI taxid as the query (taxid exclusion) to simulate novel genomes. **b**, Accuracy of BlobTools2 after removing megablast hits to the source assembly, organelle or plasmid sequence (source exclusion) and summing alignment bit scores by taxon across the remaining hits (from up to 50 targets per fragment). **c**, Paired accuracy difference (percentage points) between QuickClade 32k and BlobTools2 after exclusion; positive values favor QuickClade. Scoring, source weighting and 95% bootstrap bands (1,000 resamples of sources, paired across classifiers in **c**) match the fragment benchmark (Figure 2). Horizontal lines mark 90% accuracy in **a,b** and zero difference in **c**. The ≥100-kb prokaryotic genus average weights the four lengths equally within bacteria and archaea and then weights both domains equally. Pre-exclusion accuracy is shown separately (Figure 2d; Extended Data Figure 3b).

Before exclusion, both tools performed similarly on these long bacterial and archaeal fragments (∼98% for QuickClade 32k versus ∼97% for BlobTools2). After exclusion, QuickClade 32k stayed ∼31 percentage points higher (Figure 2d, Extended Data Figure 3b and Figure 3c). These averages cover the 39,976 of 40,000 fragments (100 to 1,000 kb) with a named genus, weighting source assemblies equally within each domain and length and weighting all eight combinations equally. Across the four lengths ≥100 kb, QuickClade 32k led BlobTools2 by ∼46–52 percentage points on bacteria and ∼12–14 points on archaea, consistent with fewer same-genus BLAST references for bacteria. All eight comparisons were significant after correcting for 537 paired tests (adjusted *P* = 0.0014 for each; Figure 3c).

Across all 537 paired comparisons after exclusion, QuickClade 32k was more accurate than BlobTools2 in 397 cases, BlobTools2 was more accurate in 50, and 90 showed no difference at a 5% false discovery rate (Figure 3c and Supplementary Table 4). Exclusion lowered mean genus accuracy on fragments ≥100 kb by ∼30 percentage points for QuickClade 32k versus ∼53 points for BlobTools2, weighting bacteria, archaea, eukaryotes and viruses equally (Supplementary Information). Even after taxid exclusion, QuickClade 32k still assigned the correct genus to more than half of bacterial fragments ≥5 kb and archaeal fragments at every tested length (Figure 3a).

### Species-level resolution across cellular, viral and mitochondrial genomes

When an organism is already represented in reference databases, many analyses require species-level rather than genus-level assignments. Averaging accuracy across fragment lengths and source genomes for all seven sequence groups, QuickClade 32k achieved ∼87% species accuracy on bacteria, ∼80% on archaea, ∼73% on eukaryotes and ∼94% on viruses (Extended Data Figure 6a–d). Kraken 2 performed well on viruses (∼93%) but dropped on cellular genomes (∼50% on bacteria, ∼39% on archaea and ∼19% on eukaryotes). With source genomes present in its BLAST database, BlobTools2 reached ∼91% to >99% across these four groups. On organelles, QuickClade 32k outperformed BlobTools2 for mitochondrial host species (∼90% versus ∼84%; Extended Data Figure 6f), while BlobTools2 led on plastids (∼90% versus ∼71%; Extended Data Figure 6e). On plasmids, host-species accuracy was highest for BlobTools2 (∼98%), followed by Kraken 2 (∼81%) and QuickClade 32k (∼68%; Extended Data Figure 6g).

**Extended Data Figure 6.**
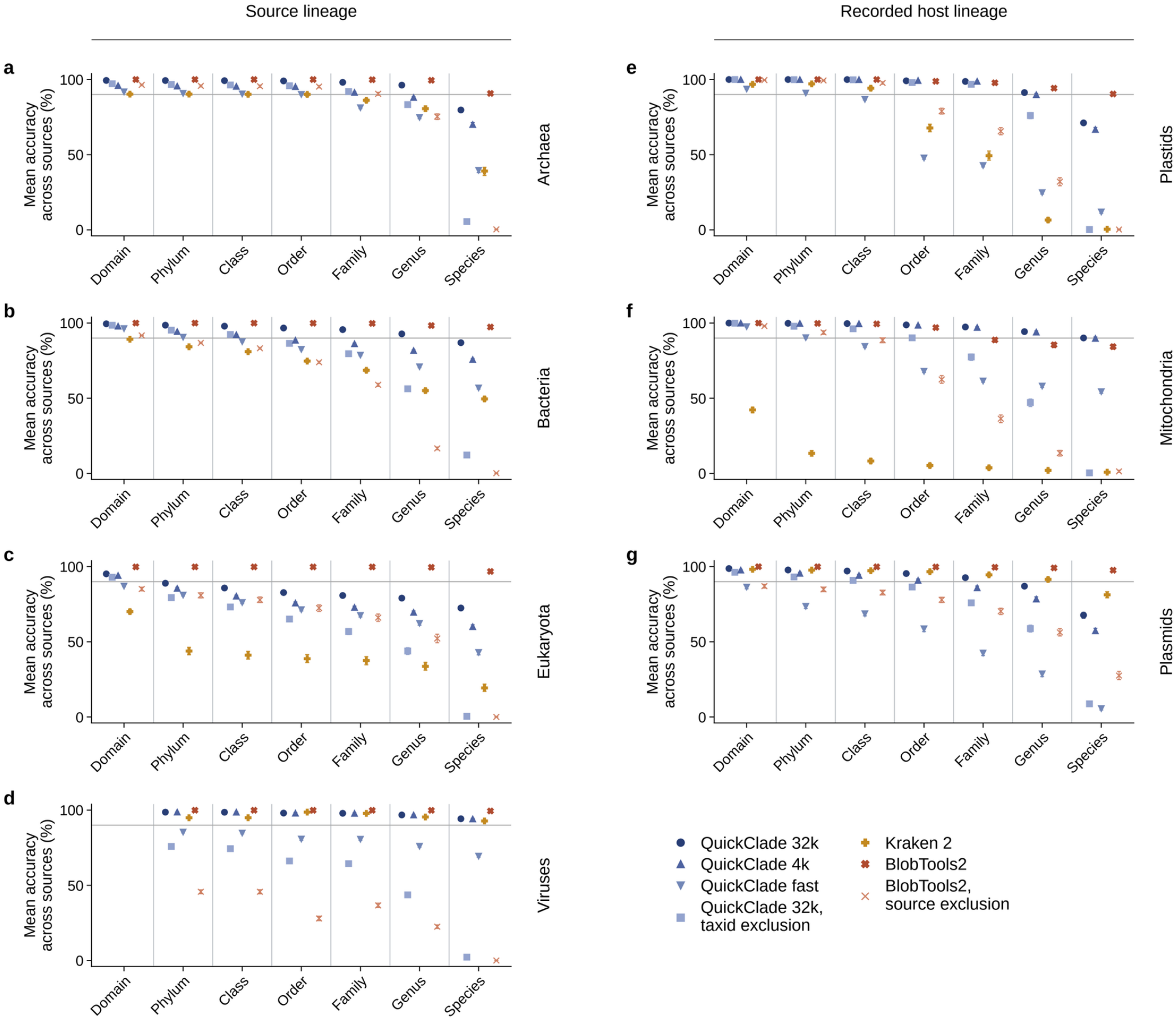
Accuracy at each taxonomic rank averaged across fragment lengths. **a–d**, Mean taxonomic classification accuracy across ranks for archaeal (**a**), bacterial (**b**), eukaryotic (**c**) and viral (**d**) fragments from the 390,000-fragment benchmark (Figure 2), scored against the source lineage (viruses have no domain rank). **e–g**, Mean host-lineage accuracy for plastid (**e**), mitochondrial (**f**) and plasmid (**g**) fragments, scored against the RefSeq host lineage. Viruses and plastids were tested at nine lengths (1 to 100 kb), and the remaining groups at 12 lengths (1 to 1,000 kb). For each source assembly or reference sequence, accuracy was averaged within each tested length and then equally across its available lengths; points show the unweighted mean across sources. Scoring matches the fragment benchmark (Figure 2), and taxid exclusion (QuickClade 32k) and source exclusion (BlobTools2) match the novel-genome benchmark (Figure 3). Error bars show 95% intervals from 1,000 paired bootstrap resamples of sources (keeping all lengths from each source together). The horizontal line marks 90% accuracy.

### Family-level classification of MAGs from unrepresented species

Taxid exclusion simulates novelty using RefSeq genomes, but environmental MAGs often come from species absent from reference databases. We evaluated 2,000 bacterial and archaeal MAGs from GenBank whose species were missing from QuickClade’s reference databases (Supplementary Table 5, which also lists each MAG’s Genome Taxonomy Database (GTDB) lineage). On whole MAGs, QuickClade 32k agreed with the NCBI lineage in GenBank on >99% of genomes at domain, ∼96% at phylum, ∼93% at class, ∼87% at order, ∼81% at family and ∼70% at genus. Only MAGs with a named taxon at each rank were scored, including 427 at genus. When MAG contigs were classified individually, agreement was ∼65% at family and ∼54% at genus on contigs <5 kb, rising to ∼79% and ∼67% on contigs ≥100 kb (Supplementary Table 6).

QuickClade and Kraken 2 normally rely on different default databases, so we also compared them head-to-head using the same sparse reference set of 512 bacterial and archaeal RefSeq assemblies (one per genus, excluding all MAG species; QuickClade retained its bundled RNA references and gene-calling models). We classified one 10-kb fragment from each of the 2,000 MAGs and one 100-kb fragment from each of the 1,248 MAGs with a contig ≥100 kb (Extended Data Figure 7a,b). QuickClade 32k assigned a genus to every fragment, while Kraken 2 assigned a genus to ∼42% at 10 kb (835 of 2,000) and ∼80% at 100 kb (1,001 of 1,248). At 10 kb, QuickClade 32k matched the NCBI domain on ∼95% of fragments, compared with ∼52% for Kraken 2, which left ∼47% (932 fragments) unassigned even at domain rank.

On this sparse reference set, however, Kraken 2 matched the NCBI genus more often than QuickClade 32k among MAGs with a named genus: ∼39% versus ∼31% at 10 kb (427 MAGs) and ∼62% versus ∼38% at 100 kb (312 MAGs). The MAG’s NCBI genus was present among the 512 references for most of these fragments (380 of 427 at 10 kb and 288 of 312 at 100 kb). For the remaining fragments whose genus was absent (47 at 10 kb and 24 at 100 kb), unfiltered QuickClade 32k still returned its highest-scoring reference, while Kraken 2 left 30 and four unassigned, respectively. When both classifiers assigned a genus, they disagreed on ∼81% of fragments at both lengths (678 of 835 at 10 kb and 812 of 1,001 at 100 kb; Extended Data Figure 7). For sparse reference databases, we recommend filtering single-fragment QuickClade 32k assignments by confidence.

**Extended Data Figure 7.**
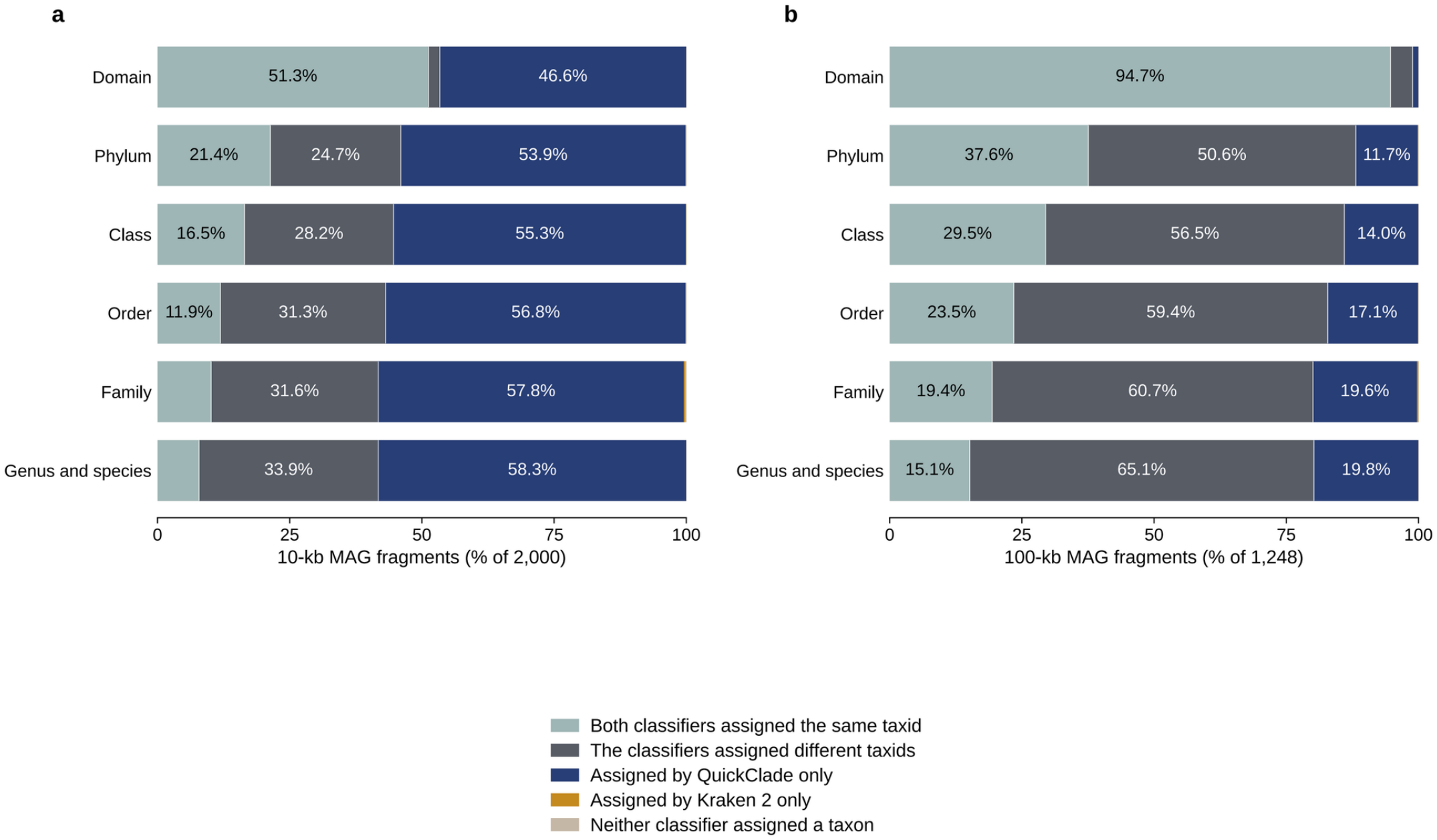
QuickClade and Kraken 2 assignments for fragments of MAGs from novel species. **a,b**, Agreement between QuickClade 32k and Kraken 2 on 10-kb (**a**; 2,000 GenBank MAGs: 1,850 bacterial and 150 archaeal) and 100-kb (**b**; the 1,248 of those MAGs with a contig ≥100 kb: 1,140 bacterial and 108 archaeal) fragments classified against a shared database of 512 bacterial and archaeal RefSeq assemblies (one per genus, none sharing an NCBI species taxid with any MAG). QuickClade retained its bundled RNA references and gene-calling models. Bars show the percentage of fragments at each rank assigned the same taxid by both tools, different taxids, or assigned by only QuickClade, only Kraken 2 or neither; lineages lacking a named taxon at a rank count as unassigned. Genus and species share a row because every fragment fell into the same category at both ranks. Because panel **b** includes only MAGs with a ≥100-kb contig, differences between panels reflect both fragment length and MAG subset. This classifier comparison is independent of the NCBI lineages in GenBank (Supplementary Tables 5 and 6).

### Pairing QuickClade with Tiara and geNomad identifies organelle and plasmid hosts

In metagenomic assemblies, annotating organelle and plasmid contigs requires two distinct steps: identifying the sequence type and linking the contig to its host organism. We paired Tiara^26^ (for plastids and mitochondria) or geNomad^27^ (for plasmids) with QuickClade 32k to assign host species independently and joined the outputs by fragment identifier (Figure 4a). Across 18 illustrative reference sequences (six per group), this workflow correctly called both sequence type and host species on all five 10-kb fragments, although errors still occurred at other fragment lengths (Figure 4b; Supplementary Table 7). Unlike tools that identify plasmid-like sequences (such as PlasFlow^28^) or predict broader host range (such as MOB-suite^29^), this workflow targets the specific host species associated with each reference plasmid in RefSeq.

**Figure 4.**
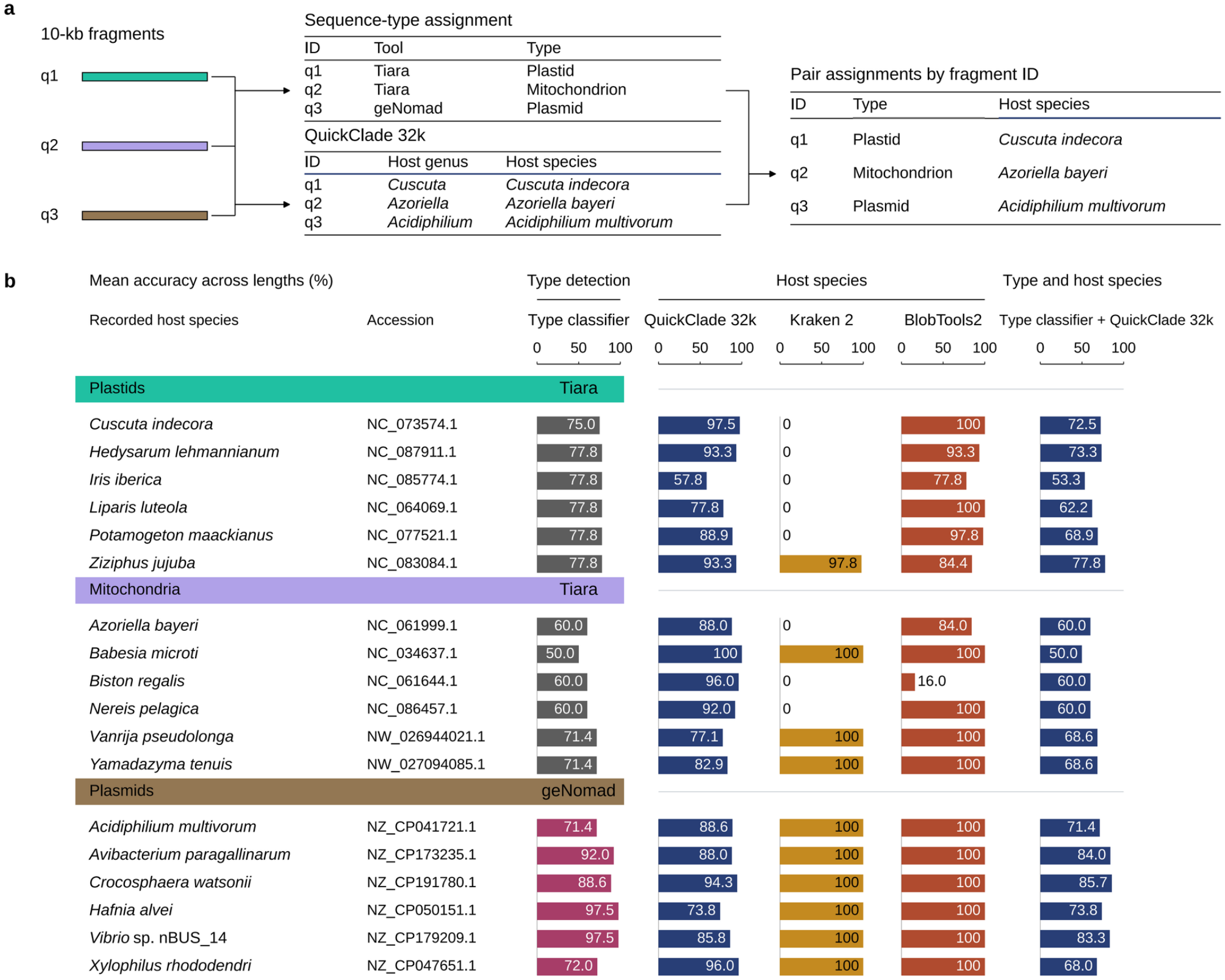
Organelle and plasmid detection combined with host assignment by QuickClade. **a**, Combined annotation workflow illustrated with three 10-kb fragments. Tiara identifies plastid or mitochondrial DNA, geNomad identifies plasmid DNA and QuickClade 32k independently assigns the host lineage; outputs are joined by fragment identifier. **b**, Performance across 18 illustrative reference sequences (six each for plastids, mitochondria and plasmids) drawn from the full 3,000-reference benchmark (Extended Data Figure 8). Bars show mean accuracy across tested lengths (weighted equally per length) for sequence-type detection (Tiara or geNomad), host-species assignment (QuickClade 32k, Kraken 2 and BlobTools2) and combined type-and-host accuracy using QuickClade 32k. These 18 examples were chosen from references whose five 10-kb fragments were all correctly typed and assigned to their RefSeq host species by QuickClade 32k (prioritizing examples where Kraken 2 also succeeded), and summarize all 796 fragments available across lengths (20–111 fragments across four to nine lengths per reference). Expected host species are those annotated in RefSeq.

**Extended Data Figure 8.**
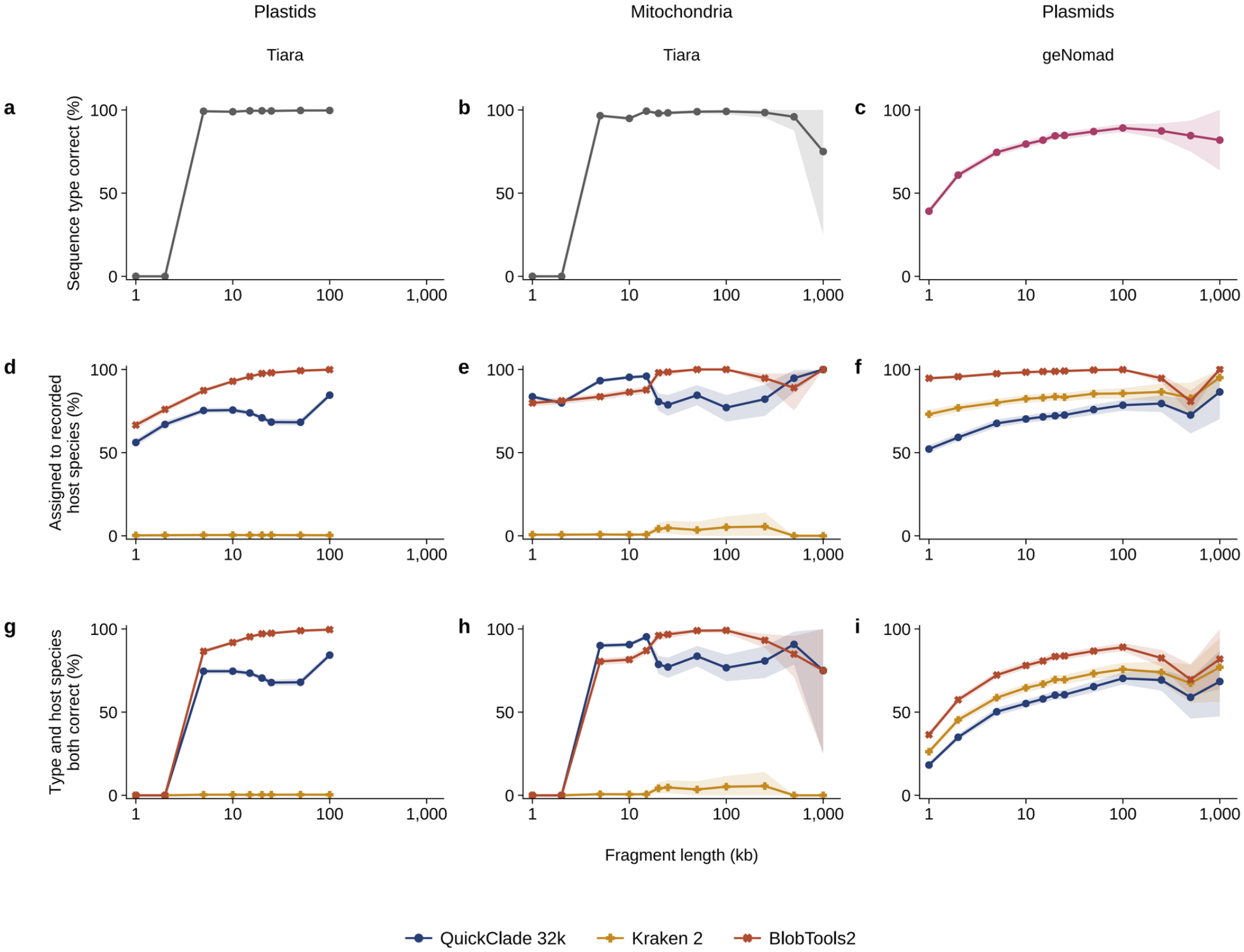
Organelle and plasmid detection and host assignment across fragment lengths. **a–c**, Sequence-type detection accuracy across fragment lengths for plastids (**a**, Tiara), mitochondria (**b**, Tiara) and plasmids (**c**, geNomad). **d–f**, Host-species accuracy on the same fragments for QuickClade 32k, Kraken 2 and BlobTools2. **g–i**, Joint accuracy requiring both a correct sequence type and the correct RefSeq host species. The benchmark covers 165,000 fragments from 3,000 reference sequences with a host species named in RefSeq: 45,000 plastid fragments across nine lengths (1–100 kb) and 60,000 mitochondrial and 60,000 plasmid fragments across 12 lengths (1–1,000 kb; 5,000 fragments per length). All three rows evaluate the same fragments, and unassigned fragments count as incorrect. Tiara used a 3-kb minimum length and returned no calls at 1 or 2 kb. Points show unweighted means across reference sequences (after averaging within each reference), and shaded bands show 95% intervals from 1,000 paired bootstrap resamples of references. Because only long references contribute at large lengths (including four mitochondrial genomes at 1 Mb), sample composition varies with length.

We evaluated this combined workflow across the full benchmark of 165,000 fragments from 3,000 reference sequences (45,000 plastid, 60,000 mitochondrial and 60,000 plasmid; Extended Data Figure 8). Tiara enforces a 3-kb minimum length and made no calls at 1 or 2 kb; geNomad’s plasmid detection rate rose from ∼39% at 1 kb to ∼89% at 100 kb (Extended Data Figure 8a–c). On 10-kb fragments, QuickClade 32k was the most accurate classifier for mitochondrial host species (∼95%), while BlobTools2 led on plastids (∼93%) and plasmids (∼98%; Extended Data Figure 8d–f). Combining organelle detection and host assignment on 10-kb mitochondrial fragments, Tiara paired with QuickClade 32k reached ∼91% joint accuracy when weighting each reference sequence equally (Extended Data Figure 8g–i).

### Accurate genus assignment across whole genome assemblies

Taxonomic classification is also needed for complete isolate genomes and genome bins. We tested whole-genome classification on 400 RefSeq assemblies (100 each of bacteria, archaea, eukaryotes and viruses), classifying each assembly as a whole (Methods; Figure 5a–d). QuickClade 32k assigned the correct genus to 396 of the 400 assemblies (100 bacterial, 98 archaeal, 99 eukaryotic and 99 viral), and both QuickClade 4k (96–99%) and fast mode (97–100%) performed similarly across all four groups. Kraken 2 matched QuickClade 32k on bacteria and viruses, but assigned the correct genus to only 81 archaeal and 19 eukaryotic assemblies. With all 400 source assemblies searchable in its BLAST database, BlobTools2 reached 99–100% accuracy for both genus and species. After excluding references sharing the query’s taxid, QuickClade 32k still recovered the correct genus for 76 bacterial, 83 archaeal, 78 viral and 29 eukaryotic assemblies, with species accuracy falling to 1–24% (Figure 5a–d).

**Figure 5.**
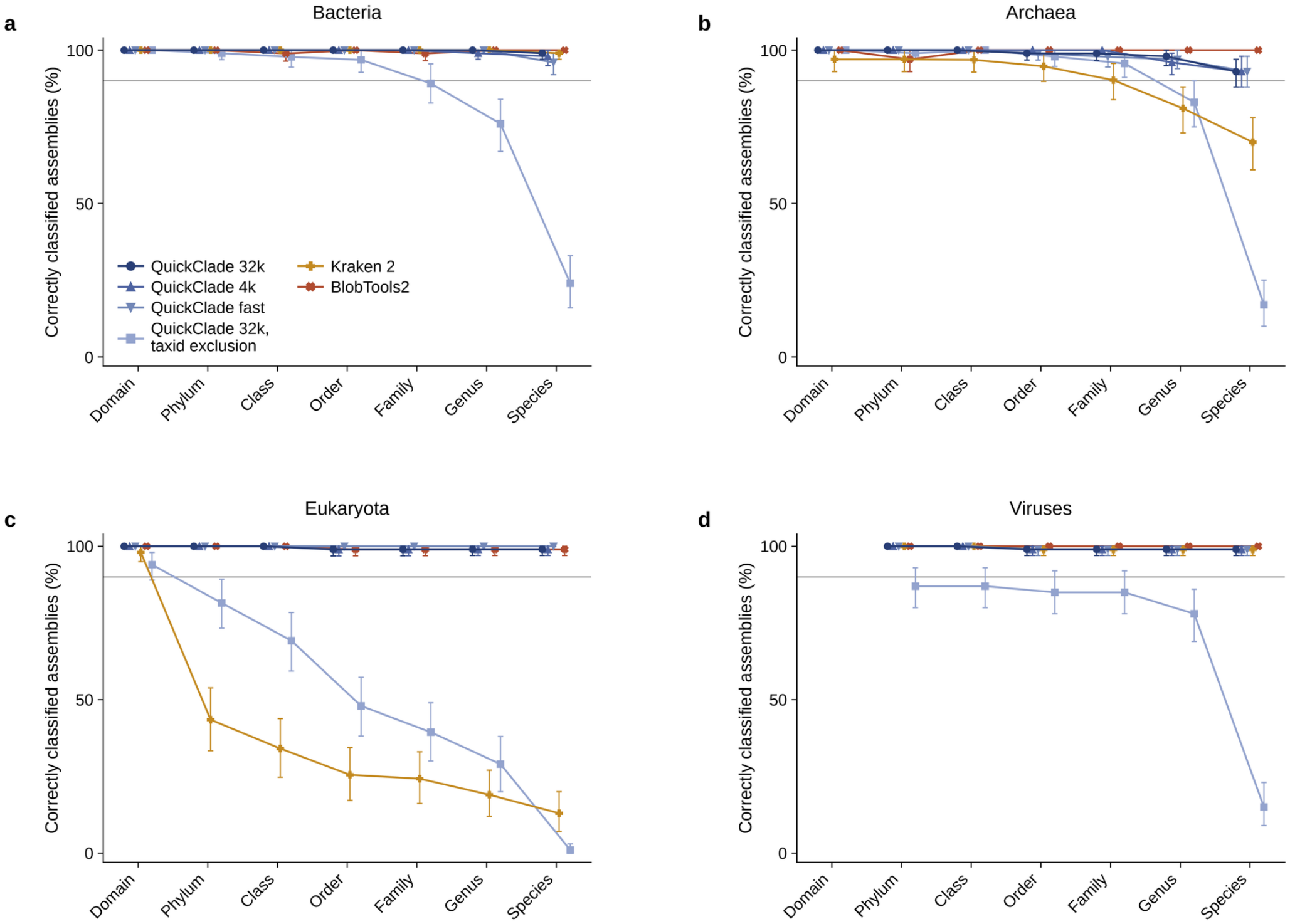
Taxonomic classification of genome assemblies. **a–d**, Whole-assembly classification accuracy across taxonomic ranks for 100 bacterial (**a**), 100 archaeal (**b**), 100 eukaryotic (**c**) and 100 viral (**d**) RefSeq genome assemblies. Each classifier received all contigs from each assembly: QuickClade pooled them into a single query, while Kraken 2 and BlobTools2 contig assignments were combined by length-weighted consensus (Methods). Points show the percentage of assemblies assigned the correct NCBI taxid at each rank among assemblies with a named taxon at that rank (viruses have no domain rank); unassigned assemblies count as incorrect. Error bars show 95% intervals from 2,000 paired bootstrap resamples of the 100 assemblies per panel (re-evaluating eligible assemblies at each rank), and horizontal lines mark 90% accuracy. QuickClade searched its standard reference database, Kraken 2 searched PlusPFP-16 and BlobTools2 searched a BLAST database containing all 400 assemblies. Under taxid exclusion, QuickClade 32k omitted references sharing the query’s taxid.

### Rapid, low-memory classification at scale

Metagenomic studies generate tens of thousands of contigs and thousands of assemblies, so runtime and memory use limit which classifiers scale to large datasets. We benchmarked scaling across three runs on an exclusive compute node using 16 CPUs with preloaded inputs and report the median. On 60,000 fragments, local QuickClade 32k finished in ∼2.7 min and local fast mode in ∼28 s, compared with ∼5.5 min for BLAST and BlobTools2 (including database construction) and ∼6 s for Kraken 2 (Figure 6a).

**Figure 6.**
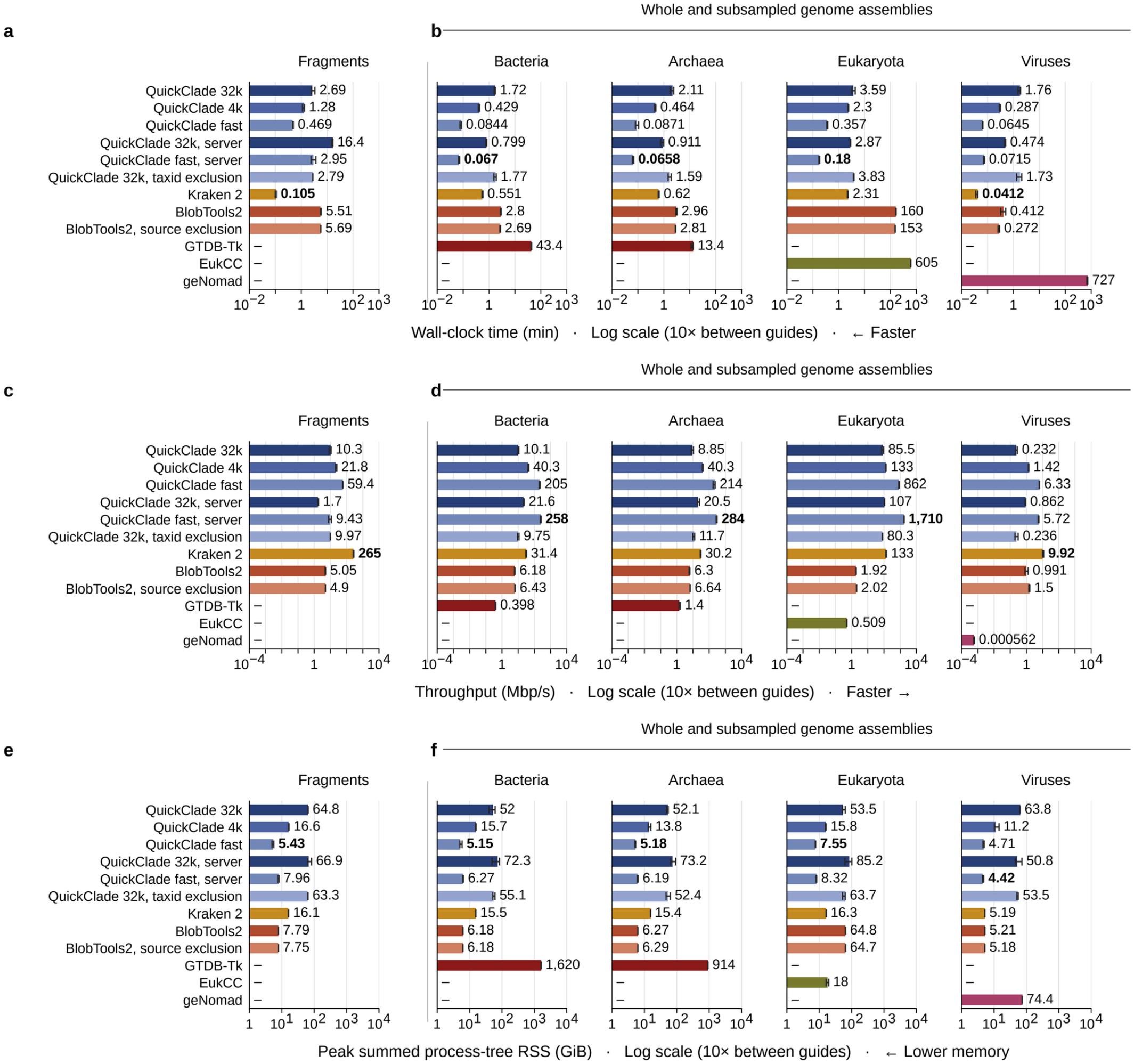
Runtime, throughput and memory use of taxonomic classification. **a–f**, Wall-clock time (**a,b**, minutes), throughput (**c,d**, megabases per second) and peak resident set size (RSS) summed across processes (**e,f**, GiB) on a log scale (adjacent vertical guides differ tenfold). The fragment batch (**a,c,e**) comprises 60,000 fragments (1 kb to 1 Mb) sampled from 69 references, and the four assembly batches (**b,d,f**) each contain 1,000 bacterial, archaeal, eukaryotic or viral assemblies (439 whole and 3,561 subsampled assemblies in total). Bars and labels show medians across three runs for 49 method-and-batch combinations (147 runs total), whiskers span the minimum and maximum, bold values mark the best result per batch and dashes indicate untested combinations. All runs used 16 CPUs on an exclusive compute node with preloaded query files. For server runs, RSS includes both server and client processes; summed RSS can count shared memory pages multiple times. GTDB-Tk classified bacterial and archaeal assemblies, EukCC assessed eukaryotic assembly quality and geNomad detected viral and plasmid sequences. Taxid exclusion (QuickClade 32k) and source exclusion (BlobTools2) match the novel-genome benchmark (Figure 3). Full per-batch timing and memory summaries are tabulated separately (Supplementary Table 8).

On batches of 1,000 genome assemblies, local QuickClade 32k finished in ∼1.7 min on bacteria and ∼2.1 min on archaea, compared with ∼43 min and ∼13 min for GTDB-Tk^30^ (Figure 6b). QuickClade 32k classified 1,000 eukaryotic assemblies in ∼3.6 min, compared with ∼10 h for EukCC^31^ to assess genome quality; on 1,000 viral assemblies, it finished in ∼1.8 min, compared with ∼12 h for geNomad^27^ to detect viral and plasmid sequences. Kraken 2 was faster than local QuickClade 32k on all four assembly batches. An initialized QuickClade 32k server sped up all four assembly batches (though it was slower than local mode on fragments at ∼16 min versus ∼2.7 min; Figure 6a,b), and an initialized fast server was quickest on bacteria (∼4 s), archaea (∼4 s) and eukaryotes (∼11 s), while Kraken 2 was fastest on viruses (∼2.5 s; Figure 6b).

Local fast mode processed ∼59 Mb/s on fragments (versus ∼10 Mb/s for local 32k) and ran 10–27× faster on assemblies (Figure 6c,d). Fast mode used ∼5.4 GiB of peak summed resident set size (RSS) on fragments compared with ∼65 GiB for 32k (Figure 6e), with lower accuracy at fine ranks (Extended Data Figure 4b). On assembly batches, local QuickClade 32k used less peak summed RSS than GTDB-Tk on bacteria (∼52 versus ∼1,620 GiB) and archaea (∼52 versus ∼914 GiB) and less than geNomad on viruses (∼64 versus ∼74 GiB), but more than EukCC on eukaryotes (∼54 versus ∼18 GiB; Figure 6f; Supplementary Table 8). Summed RSS across processes can exceed the node’s 504 GiB of physical memory because shared pages are counted multiple times. Local QuickClade fast classified thousands of assemblies in minutes on a single node within 8 GiB of memory.

### Detecting fungal and algal families outside MAG catalogs

Metagenomic binning rarely recovers low-abundance or fragmented eukaryotic genomes, leaving fungi and microalgae hidden among unbinned contigs. To measure how much eukaryotic diversity is missed by MAG catalogs, we classified all assembled contigs across 296 environmental metagenomes from the JGI QuickBin benchmark^32^ using QuickClade 32k (Figure 7a). Requiring at least one contig ≥1 kb assigned with ≥99% family confidence, QuickClade detected 39 eukaryotic families across the full assemblies (32 fungal, six green algal and one diatom family), compared with only three families in the corresponding MAG catalogs (high-quality prokaryotic bins with >90% completeness and <5% contamination plus medium-quality eukaryotic bins; Methods; Figure 7b). Across 52 metagenomes, 75 of 88 family detections came solely from contigs outside the sample’s MAG catalog (Figure 7b).

**Figure 7.**
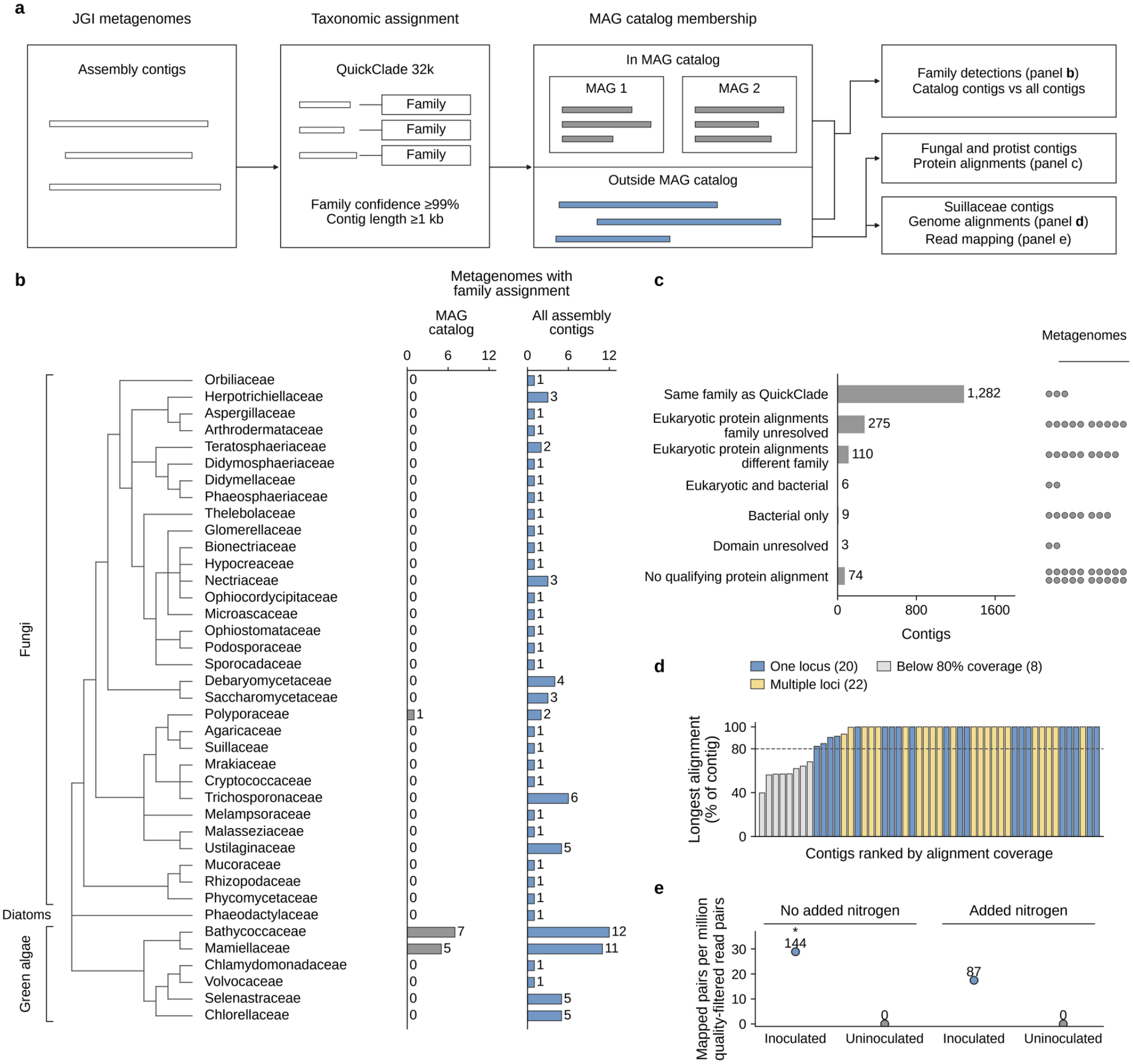
Fungal and algal families detected on contigs outside MAG catalogs. **a**, Detection workflow across 296 metagenomes from 66 studies comparing all assembled contigs against each metagenome’s MAG catalog; a family counts as detected when QuickClade 32k assigns at least one contig ≥1 kb with ≥99% confidence. **b**, NCBI Taxonomy cladogram of the 39 detected fungal, diatom and green algal families, with bars counting metagenomes detecting each family in the MAG catalog (gray) or across all assembly contigs (blue). **c**, Protein-level validation (DIAMOND blastx against eggNOG, excluding each contig’s QuickClade reference species) for 1,759 fungal and algal contigs outside MAG catalogs across 36 metagenomes (one metagenome contributed 1,600 contigs). Bars count contigs (one category per contig) and circles count metagenomes with at least one contig per category; contigs with both bacterial and eukaryotic hits are counted as mixed (including two matching QuickClade’s assigned family). **d**, Longest alignment coverage (% of contig length at ≥95% nucleotide identity) of 50 Suillaceae contigs against the *Suillus cothurnatus* reference genome (dashed line, 80% coverage), colored by single-locus alignment, multi-locus alignment or <80% coverage. **e**, Quality-filtered read pairs mapped to the 50 contigs (per million filtered pairs; numbers show raw mapped pairs) across four greenhouse libraries (one per *Suillus* inoculation and nitrogen treatment; asterisk marks the assembled library). Per-contig and per-library measurements are tabulated separately (Supplementary Tables 9 and 10).

We checked these family assignments with independent protein evidence by aligning all 1,759 contigs outside the MAG catalogs (across 36 metagenomes) against eggNOG proteins using DIAMOND blastx, excluding proteins from each contig’s QuickClade reference species (Figure 7c). Of the 1,759 contigs, 1,673 (∼95%) had translated regions supporting Eukaryota and 1,284 (∼73%) supported QuickClade’s assigned family (including two contigs that also carried bacterial hits). Another 275 contigs had eukaryotic protein hits without a resolved family, 110 matched a different eukaryotic family and nine had bacterial hits only (Figure 7c). A single metagenome contributed 1,600 of these contigs (1,273 supporting the assigned family). Among the remaining 159 contigs from 35 other metagenomes, 122 (∼77%) supported Eukaryota and 11 supported the assigned family.

In one greenhouse-soil metagenome, independent genome and read data let us check whether unbinned calls reflect real organisms absent from QuickClade’s database. QuickClade assigned 50 contigs outside the original MAG catalog to the fungal family Suillaceae. Of those 50 contigs, 42 aligned to an independently sequenced *Suillus cothurnatus* genome^33^ (absent from QuickClade’s database) at ≥95% nucleotide identity over ≥80% of the contig length (Figure 7d; Supplementary Table 9). Across the four greenhouse read libraries (spanning inoculation and nitrogen treatments), 144 and 87 read pairs mapped to these 50 contigs in the two *Suillus*-inoculated libraries, while neither uninoculated library had any qualifying mapped pairs (Figure 7e; Supplementary Table 10). The metagenome was assembled from the first inoculated library, so read mapping in the second inoculated library independently confirms *S. cothurnatus* (or a close relative) in both inoculated treatments. Sixteen of the 50 contigs were placed into bins in a later binning run, so whether this family appeared outside the original MAG catalog depended in part on the binning workflow.

### Assigning host lineages to methane-oxidation and methanobactin contigs

Surveys of environmental metagenomes often detect biogeochemical marker genes on unbinned contigs whose host organism is unknown. Using a published particulate methane monooxygenase (pMMO) screen, we selected 202 metagenomes from 35 studies (101 with all three subunits PmoA, PmoB and PmoC detected and 101 without) and searched their reassemblies for methane-oxidation markers (Methods; Figure 8a). We identified 57 contigs ≥5 kb carrying a marker gene across 45 metagenomes, including 55 with *pmoA* and two with *mmoX* (Figure 8a). QuickClade 32k assigned 36 of these contigs to a named taxon at ≥99% confidence (15 at family or genus rank and 21 above family rank), and 21 stayed unassigned at that cutoff (Figure 8b).

**Figure 8.**
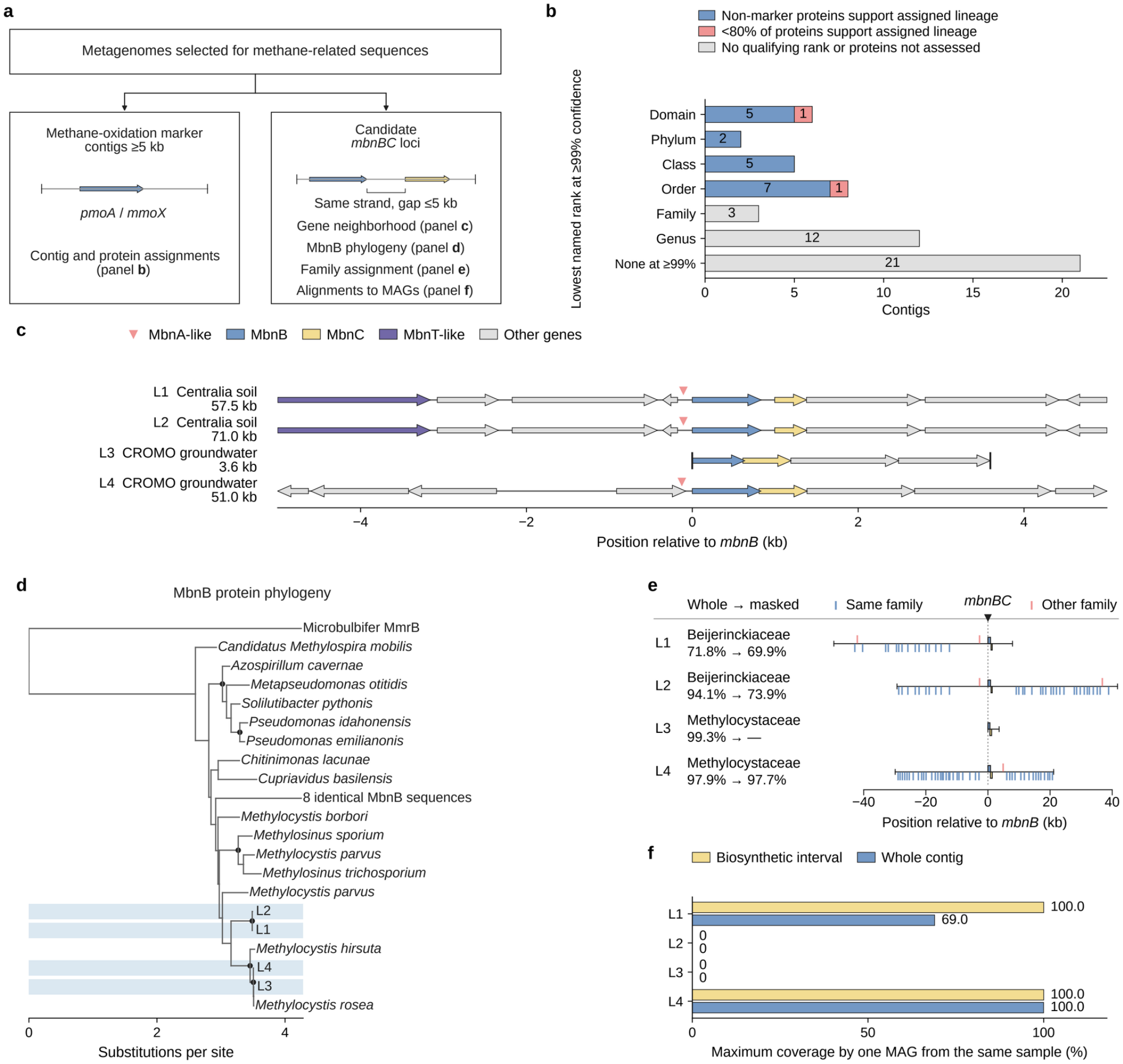
Taxonomic assignment of contigs carrying methane-oxidation marker genes or candidate methanobactin loci. **a**, Screening workflow for methane-oxidation marker genes (*pmoA* and *mmoX*) and candidate methanobactin loci across 202 metagenomes (101 with PmoA, PmoB and PmoC detected in a published screen and 101 without). **b**, Lowest named rank assigned by QuickClade 32k at ≥99% confidence across 57 marker-bearing contigs ≥5 kb. Colors indicate contigs where at least two non-marker proteins supported the assigned taxon and accounted for ≥80% of proteins assigned at that rank (blue), contigs with <80% protein support (rose), and contigs assigned at family or genus (15, not compared with proteins) or unassigned at ≥99% confidence (21; gray). **c**, Gene neighborhoods of four candidate *mbnBC* loci oriented by *mbnB* transcription, showing MbnB (blue), MbnC (yellow), MbnT-like (purple), candidate MbnA precursor genes (triangles), other genes (gray) and contig boundaries (vertical end bars). **d**, Midpoint-rooted maximum-likelihood phylogeny of MbnB (21 tips representing 28 reference and candidate sequences after collapsing identical sequences); blue bands highlight L1–L4 and dots mark ≥95% ultrafast bootstrap support. **e**, QuickClade family assignments and confidence before and after masking *mbnBC*, 2-kb flanks and other copper-related genes, aligned at the 5′ end of *mbnB* (*mbnB*, blue; *mbnC*, yellow). Ticks mark coding-sequence midpoints of flanking proteins matching the contig’s family (blue, below) or another named family (pink, above); L3 retained only 403 bp after masking (dash), preventing post-masking and flanking-protein assessment. **f**, Percentage of each biosynthetic interval (*mbnB*, *mbnC* and candidate precursor where present; yellow) and whole contig (blue) covered by the best-matching published MAG from the same sample (searching 99 MAGs across the four samples; merged alignments ≥95% identity over ≥100 bp; 0 indicates no qualifying alignment).

Non-marker proteins encoded on the same contig supported 19 of the 21 assignments above family rank; on the other two contigs, three of five proteins assigned at order rank supported Chromatiales on one, and none of three proteins assigned at domain rank supported Eukaryota on the other (Figure 8b). Particulate methane monooxygenase requires copper, and some methanotrophs acquire it using the copper-binding peptide methanobactin, synthesized by enzymes encoded by *mbnB* and *mbnC*.^34,35^ Four contigs in the 202 metagenomes carried neighboring, same-strand *mbnB* and *mbnC* homologs: two from soils at the Centralia coal-seam fire site (L1 and L2) and two from groundwater at the Coast Range Ophiolite Microbial Observatory (CROMO; L3 and L4; Figure 8c). Three loci encoded a candidate MbnA precursor peptide, but L3 ended one base from the contig boundary so precursor presence could not be determined (Figure 8c). All four candidate MbnB proteins clustered with known methanobactin biosynthesis proteins in a maximum-likelihood phylogeny (Figure 8d), with top eggNOG alignments covering >99% of each sequence at ∼65% amino acid identity for the soil proteins and >99% identity for the groundwater proteins.

QuickClade 32k assigned both soil contigs to Beijerinckiaceae and both groundwater contigs to Methylocystaceae in NCBI Taxonomy (Figure 8e). Masking each candidate locus, its 2-kb flanks and other copper-related genes tested whether these calls depended on the biosynthetic genes themselves: all three contigs retaining ≥1 kb of unmasked sequence kept their family assignment, though none reached ≥99% confidence both before and after masking (L1, ∼72% to ∼70%; L2, ∼94% to ∼74%; L4, ∼98% to ∼98%; Figure 8e). Flanking proteins supported QuickClade’s call on all three contigs, with 90 of 95 proteins assigned to a family agreeing; the five exceptions lay at several positions, including one protein assigned to Methylocystaceae ∼2.7 kb upstream of *mbnB* on each soil contig (Figure 8e).

We next checked whether published MAGs from the same metagenomes already captured these four loci. Two biosynthetic intervals (L1 and L4) aligned across their full length to a published MAG from the same sample, even though only ∼69% of the full L1 contig aligned (Figure 8f). Neither L2 nor L3 had qualifying alignments to any published MAG from its own sample (0% coverage), although both biosynthetic intervals aligned at full length to MAGs from other samples (Figure 8f). On the 71-kb L2 soil contig, QuickClade assigned Beijerinckiaceae before and after masking and 33 of 35 flanking proteins assigned to a family agreed; this links the candidate copper-acquisition locus to a bacterial family in a sample whose published MAGs lacked it. Only 403 bp remained unmasked on the 3.6-kb L3 contig, so its family assignment relies on the biosynthetic genes.

## Discussion

Contigs left outside MAG catalogs still carry genes alongside flanking sequence that points to their host lineage. Read-based taxonomic profilers estimate community composition across a sample,^36^ but assembled contigs let researchers check the taxonomic call of a target gene against neighboring genes on the same sequence. In our environmental analyses, classifying all assembled contigs assigned 50 unbinned greenhouse-soil contigs to Suillaceae and linked methane-oxidation marker contigs to candidate host lineages that could be tested against non-marker proteins on the same contig.

Genus-level accuracy depended on whether source genomes were present in the reference database. With source genomes included, BlobTools2 achieved higher accuracy on short fragments and fine ranks, staying within ∼1 percentage point of QuickClade 32k on prokaryotic fragments ≥100 kb. Excluding matching references opened a ∼31-point advantage for QuickClade 32k (∼81% versus ∼50%; Figure 3c), with post-exclusion genus accuracy of ∼69% versus ∼20% on bacteria and ∼92% versus ∼80% on archaea. This gap reflects both method design and reference coverage: QuickClade could still draw on related genomes with different taxids in its RefSeq-derived database, and BlobTools2 only re-scored remaining hits among up to 50 targets from a BLAST database holding one assembly per species. Running a fresh BLAST search after source removal might have recovered additional targets, but the results still support using QuickClade to identify candidate genera for long environmental contigs from unrepresented genomes. Future novel-lineage benchmarks should give every classifier identical reference sets, hold out entire clades prior to search, and quantify relatedness to the closest remaining reference (for example, by average nucleotide identity among prokaryotic genomes).^37^

When QuickClade 32k and Kraken 2 searched the same sparse set of 512 RefSeq assemblies on MAG fragments from unrepresented species, the two tools showed opposite trade-offs. QuickClade 32k assigned a genus to every fragment; Kraken 2 left more fragments unclassified but more often matched the MAG’s NCBI genus. Whenever both classifiers assigned a genus, they disagreed on ∼81% of fragments at both 10 and 100 kb (Extended Data Figure 7a,b). QuickClade always reports its top-scoring reference even when the true genus is absent, so filtering calls by confidence is needed when reference coverage is sparse. In this comparison, QuickClade retained its bundled RNA references and gene-calling models, and the NCBI lineage in GenBank is not an independent reference taxonomy.

Higher-rank calls often remain informative even when genus classification fails. Among archaeal fragments ≥100 kb where QuickClade 32k missed the genus, it still recovered the correct family in ∼68% of cases when assemblies were weighted equally. Rather than collapsing ambiguous alignments to a lowest common ancestor as MEGAN does,^38^ QuickClade estimates confidence separately at each rank. At a 95% genus confidence cutoff, QuickClade 32k retained ∼84% of eligible reference fragments at >99% precision, while no QuickClade fast call reached 70% genus confidence (Supplementary Table 2). Cutoffs calibrated on reference fragments will still need testing on real assemblies, where chimeric contigs can merge DNA from unrelated organisms. Short contigs lacking close nucleotide relatives remain a test case for comparing protein searches, hybrid protein-and-nucleotide methods, and DNA deep-learning classifiers.^39–41^

Choosing among QuickClade configurations involves a trade-off between accuracy, speed and memory. On 60,000 fragments using 16 CPUs, median runtime ranged from ∼6 s for Kraken 2 and ∼28 s for local QuickClade fast to ∼2.7 min for local QuickClade 32k and ∼5.5 min for BLAST plus BlobTools2 including database construction (Figure 6a; Supplementary Table 8). Local fast mode used ∼5.4 GiB of peak summed RSS on fragments versus ∼65 GiB for 32k, so it runs within 8 GiB of memory when coarse ranks or whole assemblies suffice. Running an initialized 32k server reduced wall-clock time across all four assembly batches, though it was slower than local execution on individual fragments (∼16 min versus ∼2.7 min).

Protein validation in the environmental eukaryotic screen confirmed domain-level Eukaryota more often than QuickClade’s specific family call. Outside the single metagenome that contributed 1,600 of the 1,759 contigs, 122 of the remaining 159 contigs (∼77%) had eukaryotic protein support and 11 matched the assigned family (Figure 7c). Eukaryotic contig detectors such as EukRep were also evaluated on reference fragments (Supplementary Table 7).^42^ In the greenhouse-soil metagenome, 42 of 50 Suillaceae contigs outside the original MAG catalog aligned to the independently sequenced *Suillus cothurnatus* genome (absent from QuickClade’s references) at ≥95% identity over ≥80% of the contig (Figure 7d). Sixteen of those 50 contigs entered bins in a later binning run, so whether a family appears in a MAG catalog depends on the binning workflow as well as organism abundance.

Non-marker proteins on methane-oxidation contigs supported 19 of the 21 QuickClade assignments above family rank, while flanking proteins on the remaining two contigs fell below the support threshold despite high QuickClade confidence (Figure 8b). The candidate methanobactin loci also show why checking contigs from the same metagenome matters when interpreting MAG catalogs. Finding a matching locus in a MAG from a different sample shows that the pathway occurs elsewhere in the dataset, but the unbinned L2 contig places it in that specific soil sample alongside flanking proteins supporting Beijerinckiaceae (Figure 8e,f). Experimental work is still needed to determine what peptides these loci produce and whether they bind copper. Pairing fast cross-domain classification with per-rank confidence scores lets researchers screen whole metagenomic assemblies and link unbinned genes to candidate hosts without relying on MAG recovery alone.

## Methods

### How QuickClade compares query and reference sequences

QuickClade compares a query sequence to reference sequences by pooling each *k*-mer count with its reverse-complement count in a contig or an assembly (Figure 1). This yields 32 trinucleotide, 136 tetranucleotide and 512 pentanucleotide frequencies. Reference profiles are grouped by GC content. Within each GC bin, QuickClade starts near the reference whose HH value is closest to the query and scans in both directions, stopping once the HH difference exceeds the limit. The HH ratio is the sum of AA, CC, GG and TT counts divided by the sum of AA, CC, GG, TT, AT, TA, CG and GC counts.

QuickClade also filters candidates using GC content and two dinucleotide statistics. Strand balance pairs each dinucleotide count with its complement and divides the sum of the smaller counts by the sum of the larger counts. The CAGA statistic is 0.5 × [1 + (CA + TG − GA − TC)/M], where M is the number of dinucleotides containing one A/T base and one G/C base. Both denominators have a lower bound of one. Remaining profiles are compared by GC-adjusted absolute differences in 3-, 4- and 5-mer frequencies, and comparison stops if the accumulated distance exceeds the search limit. Entropy scoring was turned off in all three configurations.

We ran three configurations of BBTools 40.02 using the same reference composition profiles. QuickClade 32k and 4k used the slow preset with DynamicDemiLog 25-mer sketches containing 32,768 or 4,096 buckets, respectively. Candidate references are ranked by a composite score combining the composition distance with sketch similarity and 16S or 18S rRNA alignment identity when those comparisons are enabled. Fast mode uses composition alone. A neural network then estimates the probability of a correct assignment for each returned reference at every rank. In local mode, each fragment was classified separately using 16 threads and Java heap limits of 64, 16 and 8 GiB for 32k, 4k and fast, respectively. For each query we retained the highest-ranked reference and the confidence score at each rank. Database sizes and SHA-256 checksums are given in the Supplementary Information. An exact public copy was verified for the 4k sketch, but not for the study composition profiles or 32k sketch.

### Selection of RefSeq assemblies and sampling of sequence fragments

We selected source genomes from July 2026 RefSeq metadata^43^ and resolved their lineages against NCBI Taxonomy,^44^ requiring an available sequence, the latest accession version and a resolvable lineage. Assembly length was restricted to 0.5–25 Mb for bacteria and archaea, 1–300 Mb for eukaryotes and 1 kb–5 Mb for viruses. We favored representative or reference assemblies and higher assembly quality, capped each candidate pool at six times its target size, kept one assembly per species and sampled from phylum down to finer ranks. Target counts for fungi, protozoa, invertebrates, plants and other vertebrates were 250, 100, 250, 150 and 250, respectively. After reassigning unfilled slots from remaining eligible assemblies, the eukaryotic set comprised 637 fungal, 204 invertebrate, 122 protozoan and 37 plant assemblies.

For organelles and plasmids, we selected the longest eligible sequence per RefSeq host species within each group and sampled across sequence lengths. For plasmids we also sampled across host domains where possible. In total, the reference collection contained 5,000 bacterial, 1,300 archaeal, 1,000 eukaryotic and 5,000 viral assemblies, plus 1,000 sequences each for mitochondria, plastids and plasmids (Supplementary Table 3). The taxonomic breadth of these references spans all seven sequence groups (Figure 2b).

We sampled 5,000 fragments from each of 78 combinations of sequence group and length (1, 2, 5, 10, 15, 20, 25, 50, 100, 250, 500 and 1,000 kb), for 390,000 queries in total. Viruses and plastids were tested only up to 100 kb. References were sampled in a reproducible order determined from their accessions (initial seed 20260714). Within each reference, all valid starting positions for a given length were equally likely, and no starting position on a contig was used more than once per length. Fragments could overlap, came from the forward strand of a single contig and retained ambiguous bases. Five viral assemblies had no sequence at least 1 kb long, so 12,295 genome assemblies and 3,000 organelle or plasmid sequences contributed across lengths (Figure 2c). The Supplementary Information describes the deterministic sampling procedure.

### Fragment classification and taxonomic accuracy

Kraken 2 (v2.17.1) was run with the PlusPFP-16 database (26 February 2026), memory mapping, zero confidence and at least two hit groups. For BlobTools2 (BlobToolKit 4.5.3), we ran BLAST 2.17.0+ megablast^45^ against all 15,300 benchmark source assemblies and reference sequences, keeping up to 50 target sequences per query and one high-scoring segment per target. At each rank, the bestsum rule summed bit scores by target taxon (minimum score 50, up to 50 targets) and selected the taxon with the highest sum, without using read coverage or GC content. Five fragments whose BLAST searches did not finish after at least 48 cumulative search hours were counted as unassigned.

For the QuickClade 32k exclusion test, we removed all references matching the query’s NCBI taxid, including any that remained in the sketch results. For BlobTools2 source exclusion, we removed alignments to the source assembly, organelle or plasmid sequence from the original list of up to 50 BLAST targets per query and re-ran bestsum without searching for additional targets. The same fragments were evaluated before and after exclusion at each rank.

EukRep 0.6.7 was run with the balanced 5-mer model, a 1-kb minimum length and eukaryotic tie assignments. Tiara 1.0.3 used a 3-kb minimum (leaving shorter queries unassigned), and geNomad 1.11.2 used relaxed end-to-end classification with database 1.9 on viral and plasmid fragments. We evaluated eukaryotic detection for EukRep, broad group and organelle discrimination for Tiara, and virus or plasmid detection plus viral rank assignment for geNomad. Missing predictions counted as incorrect. Compatible broader Tiara calls were accepted for first-stage groups (Supplementary Table 7), but scoring organelle type alone or with host taxonomy required an explicit plastid or mitochondrial call.

The expected lineage of a fragment was the source organism for genome fragments and the RefSeq host for organelle and plasmid fragments. Classification was evaluated at seven ranks (domain, phylum, class, order, family, genus and species), restricted at each rank to fragments with a named expected taxon. Taxids were resolved against NCBI Taxonomy (including merged identifiers) and compared by normalized rank names. The lowest rank where predicted and expected lineages matched, together with all defined higher ranks, counted as correct even if intervening names differed. Missing assignments counted as incorrect.

Accuracy was averaged per contributing source and then weighted equally across sources within each sequence group, length and rank. For rank-level summaries across lengths, accuracy was first averaged across the lengths represented within each source (Extended Data Figure 6). We also identified the shortest fragment length at which mean accuracy and its lower 95% confidence bound reached 95% across methods, groups and ranks. For fragments ≥100 kb with incorrect or missing genus assignments, we recorded the closest shared rank (including kingdom or no shared named taxon) and averaged those fractions equally across contributing sources with at least one error.

### Bootstrap intervals, paired comparisons and calibration

We calculated 95% confidence intervals as the 2.5th and 97.5th percentiles of 1,000 bootstrap samples of contributing sources drawn with replacement, keeping all fragments from the same source together across lengths. For paired comparisons, we subtracted the accuracy of the second method from the first on the same bootstrap draws (Figure 3c, Extended Data Figures 3 and 4, and Supplementary Table 4). Two-sided *P* values were computed by subtracting the observed difference from each draw and taking twice the smaller tail fraction at or beyond ± the absolute observed difference, bounded between 0.001 and 1. Multiple-testing correction used the Benjamini–Hochberg procedure^46^ at a 5% false discovery rate across all 537 eligible combinations of sequence group, length and rank for each method pair (Supplementary Table 4).

Differences in accuracy are reported in percentage points. Mean genus accuracy on fragments ≥100 kb weighted all 22 eligible sequence group–length combinations equally. Mean prokaryotic genus accuracy after exclusion weighted the eight bacterial and archaeal combinations (100, 250, 500 and 1,000 kb) equally. For exclusion summaries across cellular and viral genomes, sources were weighted equally within each of the four groups (bacteria, archaea, eukaryotes and viruses), and the four groups were then weighted equally.

For confidence calibration, we pooled sequence groups and lengths within each configuration and rank, keeping fragments with a known taxon and a finite confidence score. Scores were binned at 0, 10, 20, …, 90, 95, 99 and 100%. Internal boundaries belonged to the higher bin and 100% was included in the last bin. In each non-empty bin, mean confidence was compared with observed correctness. Expected calibration error was the fragment-weighted mean absolute difference across bins, and maximum calibration error was the largest absolute difference. Brier scores (squared difference between confidence on a 0–1 scale and the binary outcome) and signed overconfidence (confidence minus outcome) were averaged within each source and then equally across sources (Supplementary Table 1).

At confidence thresholds of 70%, 80%, 90% and 95%, the fraction passing was computed over all fragments with a named taxon at that rank, and precision was computed among passing calls. Missing scores failed every threshold, and precision was undefined when no fragments passed. Confidence intervals for calibration, passing fraction and precision came from 1,000 bootstrap resamples of source accessions, stratified by sequence group and paired between passing fraction and precision for threshold estimates (Supplementary Table 2).

All methods used identical GC bins for genus evaluation at 10 and 100 kb, where 68,930 of 70,000 fragments had a defined genus. GC fraction was binned at 0, 0.25, 0.30, …, 0.70 and 1, with internal boundaries placed in the upper bin and 1 included in the last bin. Estimates within each sequence group, length and GC bin were averaged across source accessions using 1,000 paired bootstrap resamples. Variation among sources could not be estimated for bins represented by a single accession.

For each target taxon, the negative set contained all fragments of the same length from other named taxa at that rank across all sequence groups. A negative fragment assigned directly to the target was a false positive, and an unassigned fragment or one assigned elsewhere was a true negative. Higher lineages were used to disambiguate identical taxon names at the tested rank. Specificity was averaged across negative sources for each target taxon and then across target taxa in each displayed group. Bootstrap intervals used 1,000 paired resamples of sources within each group, holding the observed target taxa fixed.

### Effect of adjusting oligonucleotide distances for GC content

Of 14 combinations of distance metrics and search settings in unmodified BBTools 40.02, only the default GC-adjusted absolute distance returned results for every query. In an exploratory comparison keeping feature weights, scaling and widened GC filters constant, the adjusted distance reproduced the original output on 200 pilot queries. We sampled one 10-kb and one 100-kb fragment from each of 20 assemblies per genome group (bacteria, archaea, eukaryotes and viruses) and resampled assemblies to compare genus accuracy under adjusted and unadjusted distances, keeping both lengths and both metrics paired (Supplementary Information, “Effect of GC adjustment on classification of the same fragments”).

### Taxonomic assignments for GenBank MAGs and their fragments

GenBank MAGs were selected using GTDB release R232 metadata,^47,48^ requiring CheckM2^49^ completeness ≥90%, contamination ≤5%, assembled length 0.5–20 Mb and a resolvable NCBI taxid. MAGs from species present in any QuickClade reference database were excluded. One MAG per species was selected within NCBI phyla by ranking candidates on completeness, contamination, length and accession and sampling with base seed 20260824. One suppressed contaminated accession was replaced in its sampling group. The final set contained 1,850 bacterial and 150 archaeal MAGs from 2,000 BioSamples and 247 BioProjects (Supplementary Table 5).

Using the standard databases, we classified each whole MAG and all 177,403 individual contigs with QuickClade 32k, 4k and fast, plus a 32k run excluding references with the same taxid. Contigs were grouped into six length classes (<5, 5–<10, 10–<25, 25–<50, 50–<100 and ≥100 kb). Normalized rank names were compared with each MAG’s NCBI lineage in GenBank across eight ranks (domain through species, including kingdom), crediting defined higher ranks above the finest match and averaging first within each MAG and then equally across MAGs. Intervals used 1,000 BioProject bootstrap resamples keeping all MAGs in a project together. Project-weighted estimates and 1,000 individual-MAG resamples were also computed (Supplementary Table 6).

To compare QuickClade and Kraken 2 on a matched reference set (Extended Data Figure 7), we constructed a shared catalog of 512 RefSeq assemblies (481 bacterial and 31 archaeal; 17,964 nucleotide records) containing one assembly per genus, starting with all 170 genera overlapping with the GenBank MAG lineages and sampling additional genera prior to classification (seed 20261005). None shared an NCBI species taxid with the MAGs. For each eligible MAG and length, one fragment was sampled uniformly across valid starting positions using taxon-free query identifiers, giving 2,000 fragments at 10 kb and 1,248 at 100 kb. Sixteen additional 10-kb fragments taken directly from the reference assemblies were classified separately to verify database contents.

QuickClade and Kraken 2 received identical reference nucleotide records and NCBI taxonomy. QuickClade ran with custom composition profiles and 32,768-bucket 25-mer sketches with blacklist filtering disabled, while keeping its bundled RNA references and gene-calling models. Kraken 2 used 35-mers, 31-base minimizers, no database masking and zero confidence. At each rank we tallied fragments where both methods returned the same taxid, different taxids, a call from only one method or no call. Comparisons against GenBank MAG lineages included only fragments with a named taxid at that rank, keeping unassigned fragments in the denominator, and paired differences used 2,000 BioProject bootstrap resamples. A sensitivity analysis flagged fragments with a single minimap2 alignment covering ≥95% of the query at ≥99% nucleotide identity.

### Identification of organelle and plasmid fragments and their hosts

We linked Tiara or geNomad sequence-type calls to QuickClade, Kraken 2 or BlobTools2 host assignments by sequence identifier. Joint accuracy required both the correct specific type (plastid, mitochondrion or plasmid) and a host match at the evaluated rank or lower. Missing or less specific type calls did not qualify. For the 18 illustrative examples (Figure 4b), we required a named host genus and species, at least five 10-kb fragments, and correct sequence type plus QuickClade 32k host species on every 10-kb fragment. References where Kraken 2 also assigned the RefSeq host species were given priority. We selected six distinct host genera per group, broke ties by accession hash and ignored BlobTools2. These 18 references supplied 796 fragments across available lengths, weighted equally by represented length within each reference.

The full organelle and plasmid benchmark used 45,000 plastid, 60,000 mitochondrial and 60,000 plasmid fragments from 1,000 reference sequences per group (Extended Data Figure 8). Within each sequence group, length and rank, the same fragments were used for type detection, host assignment and joint accuracy, with reference sequences weighted equally. Curves used 1,000 paired resamples of reference sequences. For the 1-Mb mitochondrial subset with four references, we enumerated all 256 ordered resamples with replacement.

### Classification of genome assemblies as single queries

For whole-assembly classification, we tested 400 RefSeq assemblies (100 each from bacteria, archaea, eukaryotes and viruses) selected independently of classifier output. All methods received the complete set of FASTA records for each assembly. QuickClade pooled all records into a single query. Because the top-ranked taxid was identical across all three technical runs for every configuration and assembly, we scored the first run.

Kraken 2 used the same settings as on fragments. Each classified sequence was weighted by length and its support was propagated to ancestral taxa. Consensus selected the deepest non-root taxon supported by ≥50% of classified bases, or the deepest non-root taxon with any support if none reached 50%, with ties broken by total support, direct support and taxid. BlobTools2 searched the 400 source assemblies with the megablast and bestsum settings above and chose the top taxon at each rank when it accounted for ≥50% of bases assigned at that rank. Ties were broken by label order, and the rank was left unassigned if no label met the threshold. For whole assemblies, a call counted as correct only if the NCBI taxid matched at the evaluated rank. Undefined source ranks were excluded and missing calls counted as incorrect. Confidence intervals came from 2,000 paired bootstrap draws of 100 assemblies per group, using the 2.5th and 97.5th percentiles of draws with at least one eligible assembly.

### Runtime and peak resident memory

We timed 49 combinations of classification method and dataset three times each on exclusive x86-64 nodes with 16 CPUs allocated (on nodes with 64 logical CPUs and 515,674 MiB of allocatable memory). The fragment batch comprised 60,000 sequences from 69 references. Each assembly batch had 1,000 queries per genome group, totaling 439 whole and 3,561 subsampled assemblies. Classifiers received identical inputs copied to local storage and read once before timing to warm the file cache.

Local runs were timed from program startup until output completion, including BLAST database construction for BlobTools2 and taxid filtering for QuickClade 32k exclusion mode. Server runs were timed from client request after server initialization until output creation. The 32k server processed serial batches of up to 400 queries with a 96-GiB server heap and 8-GiB client heap, while the fast server ran a single stream with 16-GiB and 4-GiB heaps.

Resident set size was sampled every 50 ms and summed across the process tree, including server and client for server runs (which can count shared physical pages multiple times). Throughput in Mb/s was total input bases divided by elapsed seconds and one million. The median and range of three runs were calculated for each method and batch (Figure 6; Supplementary Table 8).

Assembly timing comparisons used GTDB-Tk 2.6.1 (GTDB R226), geNomad (database 1.9) and EukCC2 2.1.3 (command-line version 2.1.2, database 1.2). EukCC2 ran four concurrent four-thread jobs with one evolutionary placement thread and the known fungal, protozoan or plant clade. Assemblies lacking EukCC markers or falling below GTDB-Tk alignment coverage thresholds were counted as completed queries without estimates.

### Detection of eukaryotic families in metagenome assemblies

Using QuickClade 32k contig assignments from the JGI QuickBin benchmark,^32^ we compared eukaryotic family detections between qualifying MAG catalogs and complete metagenome assemblies. Processing failed for two of the 298 assemblies (IMG3300046507 and IMG3300055294), which were excluded from both counts. The remaining 296 assemblies spanned all 66 studies. Catalog contigs belonged to any qualifying bin from the original binning methods: prokaryotic bins with CheckM2 completeness >90% and contamination <5%, or eukaryotic bins rated medium quality in the original EukCC analysis. Contigs found only in bins below these thresholds counted as outside the catalog.

A family was counted once per metagenome if at least one contig ≥1 kb was assigned to the family of a cellular reference at ≥99% confidence. The same rule applied to catalog contigs and full assemblies (which include catalog contigs). Detected families were connected in a cladogram through their NCBI taxonomic ancestors (Figure 7b).

We checked protein evidence for all 1,759 non-catalog contigs ≥1 kb assigned to a named fungal or protist family (all fungal or algal) at ≥99% confidence. Windows of 3,000 bp (step size 2,500 bp) were searched against eggNOG 5.0.2 proteins^50^ using DIAMOND 2.1.24^51^ blastx in sensitive mode with translation table 1. We kept at most 50 targets and one high-scoring segment per target with *E* value ≤10^−10^, amino acid identity ≥30% and aligned length ≥60 residues. Alignments to each contig’s QuickClade reference species were removed. A translated region received a rank call only if all remaining targets with bit scores ≥90% of the highest remaining score belonged to the same NCBI taxon. Missing, unmapped or conflicting names were left unresolved.

Non-overlapping translated regions were chosen greedily by earliest finish coordinate and counted once each, although multiple regions could come from the same gene. A single translated region matching the reported family counted as support. Contigs containing both bacterial and eukaryotic regions were placed in the mixed category even if one region matched the QuickClade family (Figure 7c). A sensitivity summary excluded the metagenome that contributed 1,600 contigs.

### Reference genome alignments and read mapping for greenhouse soil contigs

After inspecting the environmental assignments, we selected all 50 Suillaceae contigs ≥1 kb with ≥99% confidence at both domain and family levels in greenhouse-soil assembly IMG3300037473 (BioSample SAMN15741245) and verified their absence from the original catalog. Contigs were searched against the *Suillus cothurnatus* VC1858 genome (GCA_016758765.1),^33^ absent as a species from QuickClade (although related *Suillus* species were present), using megablast^45^ for up to 100 targets with ≥90% nucleotide identity and *E* value ≤10^−20^. Qualifying alignments required ≥95% identity over ≥200 bp, and we recorded whether a single qualifying alignment covered ≥80% of a contig. Overlapping alignments within a scaffold were merged to count distinct loci, and multi-locus hits prevented unique placement. Membership in later QuickBin 39.94 bins was assessed separately (Supplementary Table 9).

Five million read pairs were sampled without replacement from each of four greenhouse libraries using BBTools Reformat (seed 20260915): SRR12692786 (*Suillus*-inoculated, control nitrogen, and the source of the assembly), SRR12692787 (uninoculated, control nitrogen), SRR12692973 (*Suillus*-inoculated, added nitrogen) and SRR12692950 (uninoculated, added nitrogen). Adapter prefix AGATCGGAAGAGC was removed and reads were trimmed at quality 20 with Cutadapt 5.2,^52^ requiring both mates to retain ≥75 bases with no ambiguous bases.

Reads from each library were mapped separately to the fungal genome and to the 50 candidate contigs with BBMap^53^ using global alignment, a 100-base maximum indel and discarded ambiguous mappings. Both mates of a proper pair needed mapping quality ≥20, nucleotide identity ≥95% and ≥90% sequence aligned, reported per million quality-filtered read pairs. Overlapping mates counted once toward coverage. As a duplicate-mapping check, we also counted one pair per distinct pair of alignment coordinates (Supplementary Table 10).

### Contigs carrying methane-oxidation marker genes and candidate methanobactin loci

We searched the 202 environmental metagenome assemblies for methane-oxidation marker genes with GraftM 0.15.1^54^ using *pmoA* and *mmoX* reference packages, an *E* value cutoff of 10^−10^, ≥70% profile hidden Markov model coverage and a 0.95 placement cutoff within target clades listed in the Supplementary Information. This screen found 165 marker contigs across 93 metagenomes, and we classified all 57 contigs ≥5 kb with QuickClade 32k. We reported the lowest named rank from domain through genus reaching 99% confidence, omitting species because some reference names represented uncultured organisms only.

We analyzed proteins on all 42 marker contigs ≥5 kb that had family confidence <99% or an unnamed reference family. Proteins were predicted with Prodigal 2.6.3^55^ in metagenome mode (translation table 11) and searched against eggNOG using sensitive DIAMOND blastp with the alignment cutoffs above. Proteins overlapping the verified marker gene or another detected monooxygenase subunit were excluded, and targets with bit scores ≥90% of the highest remaining score were compared at each rank. A named contig assignment at ≥99% confidence was counted as supported if at least two non-marker proteins matched that taxon and accounted for ≥80% of proteins assigned at that rank. Marker clades and subunit detection are detailed in the Supplementary Information.

All searches used SPIRE^56^ reassemblies of 202 metagenomes linked to Genomes from Earth’s Microbiomes (GEM)^2^ MAGs from the same samples, selected from Supplementary Table S2 of a published pMMO screen.^57^ Detection was defined by the presence of a curated protein in the original IMG/M metagenome. We included only metagenomes with all three subunits (PmoA, PmoB and PmoC, on the same or separate contigs) or none. Each positive metagenome was paired with a negative metagenome from the same GOLD study and habitat that used the same sequencing and assembly methods and had an assembly length within a factor of four (101 pairs across 35 studies). Candidate methanobactin loci came from Centralia soils^58^ and CROMO groundwater.^59^ All contigs ≥1 kb were screened for MbnB and MbnC using Prodigal (metagenome mode, translation table 11) and antiSMASH profiles,^60^ requiring separate DUF692 and MbnC hits on the same contig and strand separated by ≤5 kb, with sequence scores ≥40 and ≥150, ≥60% model coverage and sequence *E* value ≤10^−5^.

Within 2 kb of *mbnB*, we searched same-strand open reading frames of 15–100 amino acids for MbnA precursors using TIGR04071.2. Candidates required sequence and domain scores ≥24, ≥60% model coverage and a cysteine among the last ten residues. Among alternative start sites sharing a stop codon, we retained the highest domain score and broke ties toward the shortest open reading frame.

To test locus dependence, we masked *mbnBC*, 2 kb on either side and other copper-related genes with Ns and reran QuickClade 32k whenever ≥1 kb remained unmasked. Flanking proteins outside the masked genes were searched against eggNOG using DIAMOND (≥30% amino acid identity, ≥60 aligned residues and *E* value ≤10^−10^). Hits to the QuickClade reference species were excluded, and remaining hits with bit scores ≥90% of the highest remaining score were retained. Family-level support required the same family at ≥99% confidence both before and after masking, plus at least two flanking proteins matching that family (accounting for ≥80% of family-assigned flanking proteins).

MbnB and MbnC sequences were aligned separately with MAFFT^61^ using automatic method selection. Identical sequences were collapsed, and maximum-likelihood trees were inferred under LG+G4 in IQ-TREE 2.4.0^62^ with 1,000 ultrafast bootstrap replicates,^63^ nearest-neighbor interchange optimization and seed 20260917. Homologs from the *Microbulbifer* Mmr system, which produces a different copper-binding peptide,^64^ were included for comparison. The MbnB tree was midpoint-rooted for visualization (Figure 8d).

We searched each whole contig and its biosynthetic interval (spanning *mbnBC* and the candidate precursor when present) separately against all 99 published GEM MAGs from the four source assemblies using megablast (low-complexity filtering disabled, *E* value ≤10^−10^, up to 10,000 targets and up to 100 high-scoring segments per target). Alignments of ≥100 bp and ≥95% nucleotide identity were merged within each MAG to compute fractional coverage, with ≥80% coverage in a single MAG defining recovery. We calculated maximum coverage separately for MAGs from the same sample and across all 99 MAGs, and queries without qualifying alignments were scored as zero.

## Use of generative AI

We used large language models (OpenAI Codex, Claude and Gemini) to assist with software development and manuscript editing; the authors reviewed and take full responsibility for all content.

## Data availability

No new sequencing data were generated for this study. Versioned accessions for the reference fragments (Supplementary Table 3) and GenBank MAGs used for taxonomic comparisons (Supplementary Table 5) are provided alongside classifier accuracy, calibration, runtime, memory and environmental analysis summaries (Supplementary Tables 1–10). The 4k sketch used in the benchmarks is available from <u>BBTools release v40.00</u>. Two public 32k sketch databases are available from Zenodo (<u>10.5281/zenodo.21500130</u> and <u>10.5281/zenodo.21630308</u>). Both differ in compressed file size from the study 32k database. The Supplementary Information identifies the study composition profiles and the study sketch databases by size and SHA-256 checksum.

## Code availability

QuickClade is distributed as part of BBTools. The evaluated release, BBTools 40.02, is available at https://github.com/bbushnell/BBTools/tree/v40.02. Usage and installation information are available at https://bbmap.org/tools/quickclade.

## Acknowledgements and funding

The work conducted by the U.S. Department of Energy Joint Genome Institute, a DOE Office of Science User Facility, is supported by the Office of Science of the U.S. Department of Energy under Contract No. DE-AC02-05CH11231.

## Author contributions

B.B. developed QuickClade and wrote the description of its algorithm. B.B. and J.C.V. designed the benchmarks. J.C.V. developed and ran the analyses and drafted the manuscript. F.S. analyzed the environmental MAGs. B.B. and F.S. revised the manuscript. All three authors interpreted the results.

## Additional information

The Supplementary Information contains additional methods and results, and Supplementary Tables 1–10 provide detailed benchmark and analysis summaries. Correspondence and requests for materials should be addressed to Brian Bushnell or Juan C. Villada.

