## Supplementary Information for "QuickClade for rapid cross-domain taxonomic classification of contigs and genome assemblies"

Correspondence to Brian Bushnell (bbushnell@lbl.gov) or Juan C. Villada (jvillada@lbl.gov).

ORCID identifiers:

Brian Bushnell, 0000-0002-8140-0131

Frederik Schulz, 0000-0002-4932-4677

Juan C. Villada, 0000-0003-2216-4279

### Supplementary methods and results

#### Taxonomic assignments and confidence

QuickClade compares the oligonucleotide composition of each query sequence with that of reference genomes. QuickClade 32k and 4k also compare sketches of 25-mers and, when the query and reference contain the same small-subunit rRNA gene (16S or 18S), the sequences of that gene. QuickClade fast uses composition alone (Figure 1a–e). For each query we recorded the highest-ranked reference genome returned by QuickClade and the confidence score at each taxonomic rank in its lineage.

To assess confidence calibration, we pooled the fragments whose source lineage names a taxon at the rank examined and that received a confidence score at that rank. For each QuickClade configuration and rank, we divided the percentage confidence by 100. Interval boundaries were 0, 0.10, 0.20, …, 0.90, 0.95, 0.99 and 1. A score on an internal boundary entered the higher interval, and 1 entered the last interval. Within each interval we compared mean confidence with the fraction of correct assignments. The expected calibration error is the mean absolute difference across intervals, weighted by the number of fragments in each. The maximum calibration error is the largest such difference. For the Brier score, we squared the difference between confidence and the observed outcome (1 for a correct assignment, 0 otherwise). For signed overconfidence, we subtracted the outcome from the confidence. We averaged the Brier score and signed overconfidence within each source assembly or reference sequence, then gave each of them equal weight (Supplementary Table 1).

At thresholds of 70%, 80%, 90% and 95%, the fraction passing is the fraction of fragments whose source lineage names a taxon at that rank and whose confidence reached the threshold. Precision is the fraction of fragments reaching the threshold that were assigned the correct taxon. A fragment without a confidence score remains in the denominator of the fraction passing. Precision is undefined if no fragment passes. For 95% confidence intervals, we drew 1,000 bootstrap resamples of source assemblies or reference sequences, keeping fragments from the same assembly or reference sequence together across lengths. For the threshold analyses we resampled within each sequence group and recalculated both fractions from the pooled fragment counts. For QuickClade 32k, raising the genus threshold from 70% to 95% increased precision from 99.0% to 99.5%. QuickClade fast returned no family, genus or species scores of 70% or higher in this benchmark (Extended Data Figure 1a–n and Supplementary Table 2).

#### QuickClade reference files used for classification

QuickClade 32k, 4k and fast used the same reference composition profiles. QuickClade 32k and 4k also used 25-mer sketches with 32,768 and 4,096 buckets, respectively. The sizes and SHA-256 checksums below identify the compressed reference files used in the study.

Reference composition profiles dated 24 August 2026 (246,697,425 bytes). SHA-256 9271c38b28bff9fd967e8bb8c308544e864da303c3f8e312b8281580e8913f1a.

4k sketches (1,270,805,218 bytes), available from the BBTools 40.00 release. SHA-256 4f7181c94c32e2e778ea1f4ec4edb8ba485a62549cc9460d842a5a7acaa8acc5.

32k sketches (10,825,697,123 bytes). SHA-256 5a6432827a48ccab2d5a09682eb5b1edce432262aa043df2c55d76c7833f4b3a. Two public versions on Zenodo have compressed file sizes of 11,635,049,651 and 9,771,984,148 bytes.

#### Sampling fragments from reference sequences

We selected 5,000 bacterial, 1,300 archaeal, 1,000 eukaryotic and 5,000 viral RefSeq assemblies. We gave preference to reference and representative genomes and selected no more than one assembly per species. We also selected 1,000 plastid, 1,000 mitochondrial and 1,000 plasmid reference sequences. For fragments of genome assemblies, we compared assignments with the NCBI Taxonomy lineage of the source organism. For fragments of organelle genomes and plasmids, we compared assignments with the lineage of the RefSeq host (the host organism annotated in RefSeq). Versioned accessions and reference lineages are tabulated separately (Figure 2a,b; Supplementary Table 3).

We sampled 5,000 fragments for each of 78 combinations of sequence group and fragment length (390,000 fragments). The lengths were 1, 2, 5, 10, 15, 20, 25, 50, 100, 250, 500 and 1,000 kb. Viral and plastid fragments were sampled up to 100 kb. Each fragment came from a contiguous interval on the forward strand of one reference sequence. Five selected viral assemblies contained no sequence at least 1 kb long. In all, 12,295 assemblies and 3,000 organelle or plasmid sequences contributed fragments at one or more lengths (Figure 2c).

To reconstruct fragment coordinates, use the reference files and the “Reference identifier” and “Sequence group code” columns in Supplementary Table 3. Use each group code exactly as printed. Work separately for each group and length. In each pass, starting at zero, order eligible reference identifiers by the ascending SHA-1 digest of four fields in the following order. Begin with 20260714 plus the pass number, followed by the group, length in bases and reference identifier. For this and the following digest, join fields with a colon, without spaces, write integers in decimal and encode the string as UTF-8.

For each reference in that order, hash the same group, length in bases and reference identifier, preceded by 20260714 and followed by the pass number and retry number (initially zero). Interpret the SHA-1 digest as an unsigned integer and take its remainder after division by the total number of possible starts in that reference. Count starts from zero across eligible records in the original FASTA order. A record of $N$ bases contributes $N - L + 1$ starts for a fragment of length $L$. If the selected record and start have been used at that length, increment the retry number and repeat. Skip exhausted references. Stop after 5,000 fragments. Write the forward-strand sequences, retaining ambiguous bases, in lexicographic order of reference identifier and then in pass order. Fragment identifiers are numbered from one in this output order.

A fragment entered the accuracy calculation for a rank only if its source lineage names a taxon at that rank. We identified the most specific rank at which the assigned and source taxon names agreed. We counted that rank and all defined ranks above it as correct, even if an intervening name differed. Unassigned fragments counted as incorrect. For each sequence group, length and rank, we calculated accuracy within each source assembly or reference sequence and then averaged across them with equal weight. Intervals span the 2.5th and 97.5th percentiles of 1,000 bootstrap resamples of assemblies and reference sequences with replacement. Across methods, sequence groups and ranks, we also identified the shortest tested fragment length reaching 95% accuracy. For 246 combinations of method, sequence group and rank, estimated accuracy reached 95%. When the lower limit of the 95% confidence interval also had to reach 95%, 65 combinations required a longer fragment and three never reached the threshold at any tested length (Figure 2d–f).

#### Genus accuracy by fragment GC content

We compared assignments by QuickClade 32k, Kraken 2 and BlobTools2 on the same 10- and 100-kb fragments. BlobTools2 assigned taxonomy from megablast alignments. Of 70,000 fragments, 68,930 had a genus named in the lineage of the source organism or host. We grouped fragments by GC fraction, using interval boundaries of 0, 0.25, 0.30, 0.35 and successive steps of 0.05 through 0.70, then 1. Values at internal boundaries entered the higher interval. Within each sequence group, length and GC-content interval, we calculated genus accuracy for each source assembly or reference sequence and gave each of them equal weight. Each point is plotted at the mean GC fraction of fragments in that interval (Extended Data Figure 2). We used the same 1,000 bootstrap resamples of assemblies and reference sequences for all three classifiers within an interval. The 138 intervals that contain fragments each represent between one and 928 assemblies or reference sequences. An assembly or reference sequence could contribute to several intervals. An interval with fragments from only one assembly or reference sequence gives no estimate of variation among them.

For bacterial fragments, genus accuracy across GC-content intervals ranged from 88.2% to 95.7% at 10 kb and from 93.3% to 98.1% at 100 kb for QuickClade 32k. The corresponding ranges were 49.8–70.2% and 50.0–77.2% for Kraken 2, and 99.5–100% and 99.8–100% for BlobTools2. QuickClade 32k was more accurate than Kraken 2 in all 13 plastid intervals and all 15 mitochondrial intervals that contain fragments. Kraken 2 was more accurate than QuickClade in 15 of the 22 plasmid intervals. The taxa represented and their coverage in the reference databases vary among intervals.

#### Paired comparisons of accuracy, taxon specificity and reference exclusion

For each pair of methods, we calculated the difference in accuracy on the same fragments within each sequence group, fragment length and taxonomic rank. We drew the same source assemblies or reference sequences for both methods in each bootstrap resample. Two-sided tests used the bootstrap distribution of differences centered on zero, with a minimum *P* value of 0.001. We applied the Benjamini–Hochberg correction to the 537 comparisons within each method pair. QuickClade 32k was more accurate than Kraken 2 in 413 comparisons and less accurate in 32 at an adjusted *P* value below 0.05 (Extended Data Figure 3a–d). Before reference exclusion, mean genus accuracy on fragments ≥100 kb was 97.4% for QuickClade 32k and 98.1% for BlobTools2, giving each of the 22 combinations of sequence group and length equal weight. The BLAST database of BlobTools2 contained every genome assembly and reference sequence from which the fragments were sampled. Paired differences among QuickClade configurations are summarized separately (Extended Data Figure 4a,b; Supplementary Table 4).

For fragments ≥100 kb with a named source genus that received an incorrect or missing genus assignment, we evaluated higher-rank agreement. For each fragment, we identified the most specific rank at which the assigned and source lineages agreed. We counted fragments with no agreement at any rank separately. We calculated the fractions in these categories within each assembly or reference sequence that contributed at least one such fragment, then averaged the fractions across them with equal weight. For QuickClade 32k on fragments ≥100 kb lacking a correct genus assignment, the correct family was still recovered in 54.0% of bacterial cases (95% interval 46.3–61.1%; 455 fragments across 157 assemblies) and 67.7% of archaeal cases (95% interval 55.3–79.5%; 234 fragments across 54 assemblies).

For specificity, we compared the assigned and source names directly at the rank examined. We used higher ranks to distinguish identical genus names in different lineages. Each taxon represented among the source lineages served in turn as the target. Fragments from any other named taxon at that rank and length were negatives, including fragments from other sequence groups. A negative fragment left unassigned counted as a true negative. We calculated the true-negative rate separately for each assembly or reference sequence outside the target taxon, averaged across them and then averaged across target taxa represented in the plotted sequence group. We estimated 95% confidence intervals from 1,000 paired bootstrap resamples of assemblies and reference sequences within their sequence groups, keeping the target taxa fixed. At ranks with many taxa, most fragments are negatives for any one taxon. Specificity can therefore be high even when incorrect genus assignments are frequent (Extended Data Figure 5a–e).

To simulate novel genomes that are absent from the reference database, we excluded the references of each query. For QuickClade 32k we excluded candidate references with the same

NCBI taxonomic identifier (taxid) as the query (taxid exclusion). For BlobTools2 we removed alignments to the source assembly or the source organelle or plasmid sequence, then reassigned taxonomy by summed bit score (source exclusion). Only the original megablast results for up to 50 target sequences were available for reassignment. Both classifiers could still use related references. The BLAST database held one assembly per species, so a congeneric assembly remained after source exclusion for 1,386 of the 5,000 bacterial source assemblies and 1,225 of the 1,300 archaeal source assemblies. We report accuracy by fragment length and rank for each classifier after exclusion (Figure 3a,b) and the paired difference in percentage points (Figure 3c). Across the eight equally weighted combinations of domain and length for bacterial and archaeal fragments ≥100 kb, mean genus accuracy fell from 98.3% to 80.6% for QuickClade 32k and from 97.1% to 49.7% for BlobTools2. Corresponding pre-exclusion accuracy appears separately (Figure 2d; Extended Data Figure 3b). Weighting source assemblies equally within each of the four genome groups (bacteria, archaea, eukaryotes and viruses) and weighting the four groups equally, exclusion lowered genus accuracy from 98.6% to 68.4% (−30.2 percentage points) for QuickClade 32k and from 98.4% to 45.6% (−52.8 percentage points) for BlobTools2.

#### Host taxonomy across fragment lengths

To summarize accuracy across lengths at each rank, we first averaged fragment accuracy within each source assembly or reference sequence and length, then averaged its available lengths equally and finally gave each assembly or reference sequence equal weight. The 1,000 bootstrap resamples kept lengths from the same assembly or reference sequence together. Mean host-species accuracy was 71.1% for plastids (95% interval, 70.0–72.4%), 90.1% for mitochondria (89.1–90.9%) and 67.7% for plasmids (65.7–69.5%) with QuickClade 32k. In the same order, the estimates were 90.4%, 84.3% and 97.6% with BlobTools2 and 0.4%, 0.8% and 81.2% with Kraken 2. Rank-specific results across all seven sequence groups are shown graphically (Extended Data Figure 6a–g).

#### Classification of MAGs from novel species

We selected 1,850 bacterial and 150 archaeal GenBank metagenome-assembled genomes (MAGs) using Genome Taxonomy Database (GTDB) release R232. We required CheckM2 completeness ≥90%, contamination ≤5%, an assembled length of 0.5–20 Mb and a taxid in NCBI Taxonomy. We excluded species taxids present in the reference databases for QuickClade 32k, 4k or fast, so each MAG represents a novel species relative to these databases. Each of the 2,000 selected MAGs represented a different species and BioSample. They came from 247 BioProjects (Supplementary Table 5). We compared classifier assignments with each MAG’s NCBI lineage in GenBank.

For QuickClade 32k and Kraken 2 we built reference databases from the same 17,964 nucleotide records and NCBI taxonomy for 512 RefSeq assemblies, one per genus (481 bacterial and 31 archaeal). We first included the 170 genera present among both the RefSeq assemblies and the GenBank MAG lineages, then selected additional genera in a reproducible random order. QuickClade 32k used composition profiles and 25-mer sketches from these genomes, together with its bundled gene-calling models, RNA consensus sequences and RNA *k*-mers. Kraken 2 used an unmasked nucleotide database (35-mers and 31-base minimizers). No reference genome shared a species taxid with a query MAG. Even so, 23 fragments from 15 MAGs aligned to one of the reference genomes at ≥99% identity across ≥95% of the fragment in a single minimap2 alignment. When we omitted these fragments, Kraken 2 still agreed more often with the NCBI genus.

We sampled one contiguous 10-kb fragment per MAG and one 100-kb fragment from each of the 1,248 MAGs with a contig long enough. At each rank we compared the classifiers’ taxids for every fragment, including fragments from MAGs without a named taxon at that rank. We distinguished pairs of assignments with the same taxid, pairs with different taxids, assignments from QuickClade alone or Kraken 2 alone, and fragments unassigned by either classifier (Extended Data Figure 7a,b). We also classified 16 fragments cut directly from the reference assemblies to verify both databases.

We also compared assignments from the two classifiers with each MAG’s NCBI lineage in GenBank, including a MAG only at ranks with a named taxid (counting unassigned fragments as disagreements). QuickClade and Kraken 2 matched the NCBI genus to fragments from 131 and 167 of 427 MAGs at 10 kb (30.7% and 39.1%) and from 117 and 194 of 312 MAGs at 100 kb (37.5% and 62.2%). Subtracting Kraken 2 agreement from QuickClade agreement gave −8.43 percentage points at 10 kb (95% interval, −11.88 to −1.76) and −24.68 points at 100 kb (−31.51 to −10.40). We drew 2,000 bootstrap resamples of BioProjects, keeping MAGs from the same project together and using the same sampled projects for both classifiers.

In a separate comparison using the standard QuickClade reference databases (Supplementary Table 6), we classified each of the 2,000 MAGs as a single query and each of its contigs individually (177,403 contigs in total, including contigs shorter than 1 kb). We tested QuickClade 32k, 32k after excluding references with the same taxid as the query, 4k and fast. The contig-length intervals were <5, 5–<10, 10–<25, 25–<50, 50–<100 and ≥100 kb. We compared taxon names at eight ranks from domain through species, including kingdom. Agreement at a more specific rank also counted as agreement at all defined higher ranks. At each rank and length, we calculated the fraction of contig assignments agreeing with the NCBI lineage in GenBank within each MAG and then gave those MAGs equal weight. A MAG classified as a single query contributed one observation at each rank with a named taxon.

Primary 95% confidence intervals were obtained by sampling BioProjects with replacement 1,000 times and pooling MAG values with equal weight per MAG, alongside project-weighted means and individual-MAG bootstrap intervals (Supplementary Table 6).

#### Organelle and plasmid detection and host taxonomy

We paired the detection of plastid, mitochondrial or plasmid DNA with host assignments for the same fragment (Figure 4a). We scored an organelle fragment as correctly identified only if Tiara classified it as an organelle and identified the correct subtype, plastid or mitochondrion. With the 3-kb minimum used here, Tiara made no assignment for 1- and 2-kb fragments. Correct plasmid detection required geNomad to report plasmid. We scored both measures as correct when the detector correctly identified plastid, mitochondrial or plasmid DNA and the assigned and RefSeq host lineages agreed at the rank examined or a more specific rank. The host annotated for a plasmid in RefSeq identifies one host and may cover only part of its host range. Performance under each detection tool’s native sequence classes (including eukaryotic detection by EukRep) is also tabulated, using a broader Tiara scoring rule that accepts a prokaryotic call for bacterial or archaeal fragments, an organelle or eukaryotic call for organelle fragments, and a first-stage call matching the RefSeq host domain for plasmids (Supplementary Table 7).

We also tested recognition of bacteria, archaea, eukaryotes and viruses, using fragments of the other three available at the same length as negatives. The comparison included viral fragments up to 100 kb and only bacterial, archaeal and eukaryotic fragments at longer lengths. EukRep distinguishes eukaryotic from other sequences. Tiara has no viral class. Among these four, geNomad was run only on viral fragments, so there were no nonviral fragments from which to estimate its false-positive rate or balanced accuracy. A separate comparison on viral and plasmid fragments is tabulated alongside these results (Supplementary Table 7).

For the 18 illustrative examples (Figure 4b), each reference sequence had to have a named RefSeq host genus and species and contribute at least five 10-kb fragments. Every fragment had to be identified correctly as plastid, mitochondrial or plasmid DNA by Tiara or geNomad and receive the correct host species from QuickClade 32k. This left 322 plastid, 805 mitochondrial and

295 plasmid references. We gave priority to references for which Kraken 2 also assigned the RefSeq host species to every 10-kb fragment. Within each priority group, we ordered accessions by their SHA-256 hashes and selected references representing six different host genera per sequence group. Selection was independent of BlobTools2 assignments. The 18 selected references yielded 796 distinct, potentially overlapping fragments across their available lengths (1–100 kb). For each reference we gave each length equal weight. Across references, the fraction of fragments with both correct detection as plastid, mitochondrial or plasmid DNA and the correct QuickClade host species ranged from 50.0% to 85.7%.

The full organelle and plasmid benchmark includes all 45,000 plastid, 60,000 mitochondrial and 60,000 plasmid fragments (Extended Data Figure 8a–i). Within a sequence group, length and rank, we scored detection alone, host assignment alone and both together on the same fragments with a named RefSeq host taxon at that rank. A missing detection or host assignment counted as incorrect for that measure and for the combination. We calculated each fraction within each reference sequence and then gave the references equal weight. The 95% intervals use 1,000 bootstrap resamples of reference sequences, using the same resamples for all measures and classifiers. Percentages calculated by pooling raw fragment counts can differ from the reference means because references contributed unequal numbers of fragments.

Of 1,000 mitochondrial reference sequences, 999 provided fragments at 10 kb, 47 at 100 kb and only four at 1 Mb. Each of those four contributed 1,250 overlapping 1-Mb fragments. QuickClade 32k, QuickClade 4k and BlobTools2 assigned the RefSeq host species to every fragment. Tiara identified all fragments from three references as mitochondrial. For the fourth, from *Ranunculus cassubicifolius*, it reported organelle without resolving the subtype. The proportion with both the correct mitochondrial subtype and the correct host species was therefore 75% for Tiara paired with either QuickClade 32k or BlobTools2. In a separate interval calculation for the four references, we enumerated all 256 ordered resamples of four references with replacement (95% interval, 25–100%). Kraken 2 assigned the RefSeq host genus for one reference and the host species for none.

#### Classification of genome assemblies as single queries

Each method classified the same 400 genome assemblies, 100 each for bacteria, archaea, eukaryotes and viruses, with all sequences from an assembly considered together (Figure 5a–d). BlobTools2 searched a database containing all 400 assemblies. QuickClade and Kraken 2 used their standard reference databases. QuickClade pooled the sequences of each assembly into one query and reported one reference genome. For Kraken 2 we added the length of each classified sequence to the support for its assigned taxon and every ancestor. We chose the deepest taxon below the root supported by ≥50% of the classified bases. If none met that threshold, we chose the deepest taxon below the root with any support. Among equally deep taxa, we chose first by total support, then by bases assigned directly to the taxon, then by smaller taxid. For BlobTools2 we selected the most strongly supported taxon at each rank, provided it accounted for ≥50% of the bases assigned at that rank. An exact tie went to the last taxon name in lexicographic order. We required exact agreement with the source taxid at each rank. Assemblies with no source taxid at that rank were excluded for all methods, and an assembly without an assignment counted as incorrect. For each of 2,000 bootstrap resamples, we drew 100 assemblies with replacement from the 100 bacterial, archaeal, eukaryotic or viral assemblies. We used the same resamples for all methods and ranks and recalculated the number of assemblies with a source taxid at each rank within each resample. The interval spans the 2.5th and 97.5th percentiles of the defined estimates.

#### Computing time and memory

We ran each method three times on each batch it could classify, giving 49 combinations of method and batch (Figure 6a–f and Supplementary Table 8). The fragment batch contained 60,000 fragments from 69 references, including 16,190 fragments of 1 kb and 326 of 1,000 kb. We also measured classification of 1,000 whole or subsampled genome assemblies each for bacteria, archaea, eukaryotes and viruses. Together, the four assembly batches comprised 439 whole assemblies and 3,561 subsampled assemblies. To subsample an assembly, we shuffled non-overlapping sequence fragments and added them until their combined length reached the target, from 10% to 90% of the source assembly in ten-percentage-point steps. Adding the last fragment could make the subsampled assembly slightly longer than its target. Each run had exclusive use of a compute node and 16 allocated CPUs. We copied the query sequences and reference databases to local storage and read each once before timing. For local runs the timer included startup, classification and writing the results. With an initialized server, timing began after startup and included sending the sequences and writing the results. The time for BlobTools2 included building the BLAST reference database for the timed search. For QuickClade with reference exclusion, timing included the final step that removed candidate references with the same taxid as the query.

We calculated throughput by dividing the total number of bases in the query sequences by elapsed time, in millions of bases per second. At 50-ms intervals we summed the resident memory of all processes in each run, including the server and its client where applicable. The reported peak is the largest sum observed. Memory shared between processes can contribute to that sum more than once. Each batch summary aggregates three replicate runs on the same sequences (Supplementary Table 8).

#### Protein evidence for fungal and algal families

We compared all assembled contigs with contigs in the original MAG catalog for 296 Joint Genome Institute metagenomes (Figure 7a,b). We excluded two metagenomes that QuickClade could not process (IMG3300046507 and IMG3300055294) from the 298 selected. The remaining metagenomes represented all 66 studies. The MAG catalog included bacterial, archaeal and eukaryotic bins that met its quality criteria. We counted a eukaryotic family once per metagenome if QuickClade 32k assigned at least one contig ≥1 kb to a named family with ≥99% confidence and the highest-ranked reference was the genome of a cellular organism. We applied this rule both to all contigs of the assembly and to the contigs in the MAG catalog, counting zero families in the 244 metagenomes without such an assignment. Contigs in bins below the catalog’s quality cutoff count as outside the catalog.

We examined every contig ≥1 kb outside the MAG catalog that QuickClade assigned to a named fungal or algal family with ≥99% confidence (1,759 contigs from 36 metagenomes). We translated 3-kb windows at 2.5-kb intervals using translation table 1 and searched them against eggNOG 5.0.2 proteins with DIAMOND 2.1.24 blastx in sensitive mode. We retained alignments ≥60 amino acids long with ≥30% amino-acid identity and *E* value $\leq 10^{-10}$, with up to 50 target proteins and one alignment per target. We removed alignments to proteins from the reference species reported by QuickClade. For each region, we retained targets scoring ≥90% of the highest remaining bit score. A rank remained unresolved unless all retained proteins had the same named taxon there. To count non-overlapping regions, we repeatedly selected the region ending earliest and discarded all regions overlapping it. Multiple regions could come from the same gene (Figure 7c).

Of 1,284 contigs with a region supporting the family assigned by QuickClade, two also contained a region assigned to Bacteria. Those two contigs were counted under ‘Eukaryotic and bacterial’ and the other 1,282 under ‘Same family as QuickClade’ (Figure 7c). Metagenome IMG3300047321 supplied 1,600 of the 1,759 contigs. Among the other 159 contigs, 122 contained a translated region assigned to Eukaryota and 11 contained a region assigned to the family reported by QuickClade. After excluding the reference species, only the original set of up to 50 protein targets could support an alternative assignment.

In greenhouse-soil metagenome IMG3300037473 (BioSample SAMN15741245), we selected all 50 Suillaceae contigs ≥1 kb for which QuickClade reported a fungal nuclear reference genome and ≥99% confidence at both domain and family ranks. We aligned the contigs to the *Suillus cothurnatus* VC1858 genome (GCA_016758765.1) with megablast. Alignments had to span ≥200 bp at ≥95% nucleotide identity. For 42 contigs, one alignment covered ≥80% of the contig. We merged overlapping qualifying alignments on each reference scaffold and counted each distinct interval as one locus. A later QuickBin run placed 16 of the 50 contigs in bins, although all 50 were absent from the original MAG catalog (Figure 7d and Supplementary Table 9).

We sampled five million read pairs without replacement (seed 20260915) from each of four greenhouse libraries. SRR12692786 and SRR12692787 were the libraries from the inoculated and uninoculated treatments without added nitrogen. SRR12692973 and SRR12692950 were their counterparts under added nitrogen. Cutadapt 5.2 removed adapters and trimmed ends at quality 20. We discarded a pair if either mate contained an ambiguous base or had fewer than 75 bases after trimming. We used BBMap to map the retained read pairs separately to the 50 candidate contigs and to the fungal reference genome. We required proper pairing, unambiguous placement and, for each mate, mapping quality ≥20, identity ≥95% and coverage ≥90% of the read.

Mapped read pairs were normalized per million quality-filtered read pairs in each library (Figure 7e), counting overlapping mates once toward covered bases. Deduplicated counts removing pairs whose mates mapped to identical reference sequences, strands and alignment coordinates were also computed (Supplementary Table 10). Read pairs met the mapping criteria for the candidate contigs in both libraries from inoculated treatments and in neither library from uninoculated treatments.

#### Methane-oxidation marker genes and taxonomic evidence from other genes

We screened the 202 metagenomes selected from a published screen for particulate methane monooxygenase (Figure 8a and Methods). A *pmoA* or *mmoX* sequence qualified as a marker gene if it covered ≥70% of the reference profile and was placed within a target clade specified before the screen. For the marker gene of particulate methane monooxygenase we accepted placements within Methylococcales, Rhizobiales, Methylacidiphilaceae and USCγ. For the marker gene of soluble methane monooxygenase we accepted the reference clade annotated as likely MmoX. Partial and ambiguous homologs remained unresolved. We identified 165 contigs carrying a marker gene in 93 metagenomes. We examined all 57 contigs ≥5 kb for additional monooxygenase subunits by translated BLAST against eight reference proteins. Each contig had at least one alignment with ≥30% amino-acid identity across ≥80 residues and covering ≥70% of the reference protein. Homologs of these subunits occur in both methane- and ammonia-oxidizing systems. For each contig we reported the lowest named NCBI rank from domain through genus with QuickClade confidence ≥99%. Twelve contigs reached genus, three family, eight order, five class, two phylum and six domain. The remaining 21 had no named rank at that confidence (Figure 8b).

We examined other genes on the 42 contigs ≥5 kb carrying a marker gene for which QuickClade gave no family name or <99% family confidence. We predicted proteins with Prodigal 2.6.3 in metagenome mode, using translation table 11, and searched them against eggNOG proteins with DIAMOND blastp. We excluded predicted proteins overlapping the verified marker gene or another monooxygenase subunit. At the rank reported by QuickClade, we required at least two proteins to agree and to represent ≥80% of the proteins assigned a taxon at that rank. Of these 42 contigs, 21 had a named QuickClade assignment at ≥99% confidence. Nineteen of those 21 met the protein-agreement criterion. For one contig, only three of the five proteins assigned to an order supported Chromatiales. QuickClade assigned the other contig to Eukaryota, while all three proteins with a domain assignment supported Bacteria. The remaining 15 of the 57 contigs ≥5 kb already had a family or genus assignment at ≥99% confidence and were outside the protein comparison.

#### Candidate methanobactin loci

We searched all 202 metagenomes for *mbnB* and *mbnC* homologs on the same strand and at most 5 kb apart, then examined short open reading frames near *mbnB* for an MbnA-like precursor. At four loci, the two genes satisfied the MbnB and MbnC profile criteria in this arrangement. Three had an identifiable precursor and the fourth lay at a contig boundary. The search detected both known methanobactin systems examined. Two related systems also contained proteins that scored highly against the DUF692 profile but lacked the combination of partner and precursor evidence. The DUF692 profile alone could not distinguish these four systems (Figure 8c).

We aligned the distinct MbnB amino-acid sequences with MAFFT and inferred a maximum-likelihood tree with IQ-TREE 2.4.0 and the LG+G4 substitution model. We estimated branch support from 1,000 ultrafast bootstrap replicates and midpoint-rooted the tree (Figure 8d).

We masked the *mbnBC* interval, 2 kb on either side and other identified copper-related coding sequences to test whether the taxonomic assignment depended on the biosynthetic genes. Three contigs retained ≥1 kb of unmasked sequence and received the same family assignment after masking. Only 403 bases remained on the fourth, too few for the comparison. We required the same family at ≥99% confidence before and after masking. We also required at least two proteins encoded by flanking genes to support that family and to represent ≥80% of such proteins assigned to a named family. No locus met all these criteria. At one soil locus, all proteins supporting the family were on one side of the biosynthetic genes (Figure 8e).

For each of the four candidate loci we aligned both the whole contig and its biosynthetic interval to the 99 published MAGs from the four metagenomes. The interval included the candidate precursor gene when present. We retained megablast alignments ≥100 bp long at ≥95% identity. For each contig or biosynthetic interval we merged overlapping aligned regions separately within each MAG. Recovery required one MAG to cover ≥80% of the query sequence. The highest coverage by any MAG from the same sample was compared across all four loci (Figure 8f). Two biosynthetic intervals aligned in full to MAGs from their own samples. The other two had no qualifying alignment to any MAG from their own sample, but each aligned in full to a MAG from another of the four samples.

#### Effect of GC adjustment on classification of the same fragments

We tested the GC adjustment in the oligonucleotide distance calculation by sampling one 10-kb and one 100-kb fragment from each of 20 bacterial, 20 archaeal, 20 eukaryotic and 20 viral assemblies (160 fragments from 80 assemblies). We used identical feature weights, scaling and widened GC filters for the adjusted and unadjusted distances. The highest-ranked reference taxid changed for 21 of 160 fragments. With GC adjustment, two previously incorrect genus assignments became correct and one previously correct assignment became incorrect. The adjusted and unadjusted distances gave the correct genus for 157 and 156 fragments, respectively. The difference was 0.625 percentage points (95% interval from resampling assemblies, −1.25 to 2.50). At species rank the difference was −0.625 points (−5.0 to 3.125). In unmodified BBTools 40.02, only the default GC-adjusted absolute distance completed all 200 pilot queries across the 14 tested distance-metric and search configurations.
